# Tuning Productive and Nonproductive Pathway Partitioning to Boost Cre-*loxP* Recombination Efficiency

**DOI:** 10.64898/2026.12.15.774159

**Authors:** Xianbo Chen, Shuang Wang, Yu Zhang, Jiaxuan Yang, Lei Yan, Rui Gao, Fugen Chen, Jingwei Xu, Caixia Gao, Zhubing Shi, Jia Zheng

**Author notes:** These authors contributed equally (Xianbo Chen, Shuang Wang, Yu Zhang).

## Abstract

Serine site-specific recombinases usually achieve unidirectionality by recognizing two distinct sites to generate a non-recombinable product. Simple tyrosine recombinases, such as Cre–*loxP*, act on identical sites and appear reversible, potentially limiting editing efficiency. Combining biochemical assays with cryo-EM, we captured conformational snapshots of Cre–*loxP* complexes throughout recombination and identified competing productive and nonproductive pathways. In the productive pathway, sequential synapsis and desynapsis of the N-terminal domains drive the first and second strand exchanges. After recombination, the complex adopts a nonproductive conformation that barely catalyzes the reverse reaction. The balance between these pathways therefore determines editing efficiency. Combining high-throughput phenotyping with directed evolution, we identified variants that preferentially assemble into productive conformations, thereby markedly enhancing editing efficiency. These findings reveal a mechanism that limits Cre–*loxP* recombination and may constrain other simple tyrosine recombinases, while providing a strategy for engineering more efficient recombinases for genome editing and synthetic biology.

## Introduction

Site-specific recombinases (SSRs) are enzymes that catalyze DNA recombination between short, specific target sequences (*1–3*). At their target sites, SSRs cleave the DNA backbone, exchange the DNA strands, and then rejoin the DNA (*4*). These enzymes play essential roles in various cellular processes, including resolving chromosome dimers during cell division, mediating bacteriophage genome integration and excision, and inverting regulatory DNA segments to toggle gene expression (*5–7*). In many systems, recombination proceeds in a defined direction (*4*, *8–10*). This unidirectionality is essential because otherwise the recombined product could readily revert to its original state, leading to continual interconversion between the two forms (*11*, *12*). Large serine recombinases achieve directionality by recognizing two distinct sites (*13*). For example, Bxb1 integrates a phage genome into the host genome between *attP* and *attB*, generating *attL* and *attR*, which are no longer recognized by Bxb1 (*9*). Reverse recombination can occur only in the presence of a recombination directionality factor, which binds the integrase and changes its DNA-targeting specificity (*14*).

Like large serine recombinases, some tyrosine recombinases also recognize two distinct DNA sites to catalyze recombination (*2*). For example, lambda integrase mediates integration of the phage genome into the bacterial chromosome between *attP* and *attB*, and excision between *attL* and *attR* (*8*). These reactions require different accessory proteins, such as IHF for integration and Fis, Xis, and IHF for excision, which help enforce directionality. By contrast, simple tyrosine recombinases catalyze recombination between identical sites without accessory proteins. Cre, for instance, recombines two identical *loxP* sites to cyclize the linear P1 phage genome and resolve dimeric chromosome (*15–17*). Because recombination between two wild-type *loxP* sites regenerates two same *loxP* sites, the products remain susceptible to Cre-catalysed reversal, which can limit stable product accumulation. This reversibility can be reduced using asymmetric mutant site pairs (*18*, *19*) such as *lox66/lox71* (*19–23*) and *Lox71/LoxAR2* (*24*). However, this reversibility does not imply immediate reversal within a single Cre-DNA synaptic complex: *in vitro*, post-recombination complexes are kinetically stable and refractory to reversal (*25–28*). Cre-*loxP* can also form nonproductive complexes that fail to complete recombination (*26*, *27*). These trapped states may explain both kinetic unidirectionality and limited recombination efficiency, but the underlying mechanism remains unclear (*29–31*). Cre also preferentially initiates first strand exchange on the GC strands and then preferentially perform second strand exchange on the AT strands, but the mechanism enforcing this sequential strand exchange also remains not well understood (*30*, *32–39*).

Although many efforts have been made to engineer Cre and *lox* sites (*24*, *40–48*), Cre-*loxP* editing remains incomplete *in vitro* or *in vivo* (*24*, *26*, *49*, *50*). Whether this limitation arises from the partitioning of Cre–DNA complexes between productive and nonproductive conformations remains unknown. Here, we combined cryo-electron microscopy with biochemical analyses to examine conformational dynamics during recombination. We found that four Cre subunits and two *loxP* sites assemble into two distinct conformations that partition into productive and nonproductive pathways. This pathway partitioning reveals an unexpected mechanism that limits editing efficiency. To shift this balance, we developed a high-throughput screening platform that yielded Cre variants with enhanced partitioning into the productive pathway, thereby substantially improving recombination efficiency. Our work not only reveals the molecular basis of the limited editing efficiency of simple tyrosine recombinase systems but also provides a general strategy for enhancing recombinase performance.

## Results

### Snapshots of structural dynamics along the recombination pathway

Previous studies used inactive Cre mutants or modified *loxP* sites to trap Cre-*loxP* complexes before or after the first strand exchange (*29*, *35*, *37*, *51–56*). Although this approach yielded high-resolution structures, it failed to capture the full sequence of structural changes throughout the recombination process. Because previous biochemical and single-molecule studies detected intermediate states during Cre-mediated recombination (*26*, *27*, *32*, *35*, *57–59*), we hypothesized that a reaction mixture of Cre and *loxP* substrate would contain multiple intermediates. Rapid freezing and cryo-EM should therefore allow us to visualize these key states. To test this idea, we expressed wild-type Cre in *E. coli* and purified a C-terminal His-tagged protein (**Methods**; **fig. S1A**). 2D classification showed that the His-tagged protein produced a conformational distribution similar to that of untagged Cre (**fig. S1B**). To facilitate protein purification, we used this C-terminal His-tagged recombinant Cre in subsequent experiments. We mixed purified Cre with a synthesized DNA substrate containing wild-type *loxP* sites (**Fig. 1A**) at different molar ratios and incubated the mixtures at 37°C for 1 hour (**fig. S1C-E**). A Cre: substrate ratio of 6:1 produced a mixture enriched in multiple Cre-*loxP* conformations (**fig. S1F**). We therefore used this condition to prepare the reaction mixture, purified the protein-DNA complexes, and vitrified the sample for cryo-EM (**Methods**).

**Fig. 1.**
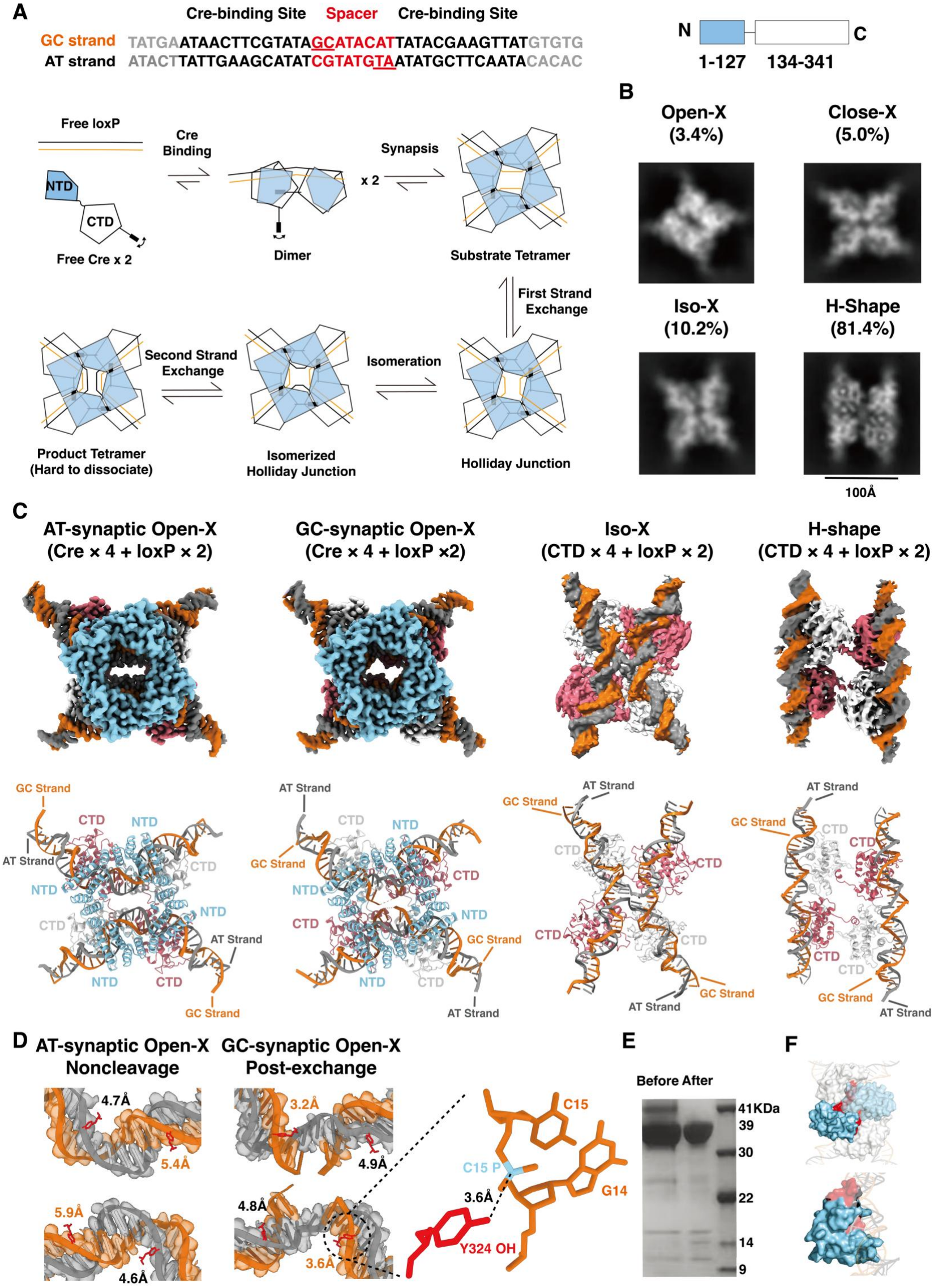
Identification of structural intermediates in Cre-*loxP* recombination. **(A)** Sequence of a DNA substrate containing a *loxP* site (top left), amino acid length of Cre NTD and CTD (top right), and the classic model of Cre-*loxP* recombination (bottom). In the top left panel, the wild-type *loxP* site contains two 13-bp invertedly repeat Cre-binding sites (black), between which is an 8-bp asymmetric spacer (red). The DNA strand in which the spacer sequence begins with 5′-GC is designated as the GC (or bottom) strand (orange), whereas the strand with a spacer starting with 5′-AT is designated as the AT (or top) strand (black). Two extra 5bp flanking arms (grey) are random sequences. In the top right panel, the numbers below NTD and CTD denote their respective starting and ending residue positions. In the bottom panel, blue and open pentagons represent NTD and CTD, respectively. Each black rectangular tail represents αN from the CTD. In the classic model, two Cre monomers bind a *loxP* site to form a dimer, and two dimers assemble into a tetramer. This tetramer preferentially enables the first strand exchange on the GC strands, forming a HJ. Following isomerization of the HJ, the second strand exchange occurs on the AT strands to complete recombination. The entire process is previously reported as reversible and involves subtle structural rearrangement (*4*, *29*, *52*). **(B)** 2D classification of tetrameric complexes identified in the Cre-*loxP* recombination reaction based on 531,504 cryo-EM particles. Four predominant 2D classes of tetrameric Cre-*loxP* complexes are shown in the top view. **(C)** Top view of Cryo-EM maps (top) and refined models (bottom) of four recombination intermediates. NTDs are shown in blue, and CTDs on the GC and AT sides are shown in red and light gray, respectively. For detailed modeling steps and structural alignment, see fig. S2 and fig. S4B,C. AT and GC strands are shown in gray and orange, respectively. **(D)** AT-synaptic and GC-synaptic Open-X structures adopt different orientations of the *loxP* duplexes. Cryo-EM maps shown in grey for AT strands and in orange for GC strands. Distances between the active site Y324 (red sticks) and the cleavage site on the AT strand (gray) in the AT-synaptic Open-X structure (left) and on the GC strand (orange) in the GC-synaptic Open-X structure (middle) are indicated. The right panel illustrates the measured distance between the active-site residue Y324 (red) and the cleavage site (blue). **(E)** SDS-PAGE analysis of Cre molecules before and after the reaction. For SDS-PAGE, 5 μL of purified Cre (∼0.1 μg/mL) and 5 μL of the recombination reaction solution were loaded following incubation of Cre and the *loxP* substrate at a molar ratio of 6:1 at 37 °C for 1 hour. **(F)** Steric clashes among the bound NTDs (Top) and between the NTD and the DNA strands (bottom) in the Iso-X structures. NTDs on the GC and AT sides are shown in blue and grey, respectively. Steric clashes are shown in red. For clarity, only one NTD is shown in the bottom panel.

We first collected cryo-EM data on a Glacios Cryo-TEM and performed 2D classification. This analysis identified four predominant classes of Cre tetramers bound to DNA (**Fig. 1B).** We named them Open-X, Close-X, Iso-X, and H-shape, which account for 3.4%, 5.0%,10.2% and 81.4% of particles, respectively (**Fig. 1B)**. The latter three had not been reported previously. We then collected data on a Titan Krios G4 Cryo-TEM and reconstructed 3D structures for three of the four classes using heterogeneous and non-uniform refinement in CryoSPARC (**Fig. 1C** and **fig. S2**). We could not reconstruct Close-X because too few particles were available. (**fig. S2C**). The global resolutions of the cryo-EM maps ranged from 2.74 to 3.68 Å (**fig. S2** and **Table S1**). We built atomic models for the Open-X structures directly from the maps (**Fig. 1C, fig. S3**, and **Table S1**). For Iso-X and H-shape, the lower resolution maps allowed us to dock only the Cre CTD and DNA into the maps (**Fig. 1C** and **fig. S3**). Open-X and Close-X were named for their resemblance to the letter X. Their main difference lies in the central region, which is open in Open-X and more closed in Close-X, with the protomers positioned closer together (**Fig. 1B).**

Higher-resolution reconstruction further divided Open-X into two subclasses that differed mainly in *loxP* duplex orientation. The AT-synaptic Open-X has the two AT strands positioned close together in the central spacer region, but they remain uncleaved. The GC-synaptic Open-X has the two GC strands brought together in the same region. In this state, the GC strands have been exchanged, but the DNA remains locally unpaired because of melting in the spacer, producing a GC-strand-exchanged Holliday junction (**Fig. 1D; fig. S4A**). AT-synaptic Open-X is most similar to the previously reported uncleaved AT-synaptic complex (*55*) (PDB id:1NZB; RMSD = 0.8 Å; **fig. S4B**). GC-synaptic Open-X is most similar to an immobile Holliday junction (*52*) (PDB 3CRX; RMSD = 2.14 Å) and, secondarily, to the pre-cleavage GC-synaptic complex (PDB 7RHX; RMSD = 2.66 Å) reported previously (*37*) (**fig. S4C**). These comparisons suggest that the cleaved GC-synaptic Open-X likely represents a Holliday-junction state immediately after the first GC-strand exchange, whereas the AT-synaptic Open-X likely represents an inactive AT-strand synaptic complex. Consistent with this interpretation, the GC-strand cleavage sites in GC-synaptic Open-X are closer to the catalytic residue Y324 (3.6 and 3.2 Å) than are the AT-strand cleavage sites in AT-synaptic Open-X (4.6 Å and 4.7 Å; **Fig. 1D**).

Iso-X appears to arise from further isomerization of the Open-X Holliday junction. Close-X likely serves as a transient intermediate between Open-X and Iso-X. Several observations support this idea. First, overall 2D structural similarity is highest between Open-X and Close-X, but lowest between Open-X and Iso-X (**fig. S4D**, top). Second, the *loxP* DNA bending angle is nearly the same in Open-X and Close-X (86° and 85°) but smaller in Iso-X (71°; **fig. S4D**, middle). Third, protomer similarity is highest between Close-X and Iso-X, but lowest between Open-X and Iso-X (**fig. S4D**, bottom). Because there were too few Close-X particles for direct 3D reconstruction, we modeled Close-X by rotating each subunit and the DNA within the Iso-X structure according to the angular differences observed in the 2D top views (**Fig. 1B** and **fig. S4E**). The resulting model suggests that Close-X is a post-cleavage state in which the first pair of DNA strands has been exchanged to form a Holliday junction (**fig. S4F**). It also suggests that spacer base pairing is re-established in Close-X, converting the central region from a melted to a reannealed state while preserving the overall X-shaped DNA geometry.

In the H-shape conformation, the two DNA fragments lie nearly parallel to each other, producing a structure that resembles the letter H rather than X (**Fig. 1B** and **fig. S4G**). Molecular dynamics simulations showed that Iso-X can smoothly transition into an H-shape-like conformation after exchanging the second strand (**fig. S4H** and **Movie S1**). This suggests that H-shape represents a state in which both rounds of strand exchange have been completed. The cryo-EM particle distribution is also consistent with this model. Together, these analyses hint a possible sequential conformational pathway: Open-X → Close-X → Iso-X → H-shape.

### NTDs synapse for the first strand exchange but de-synapse for the second strand exchange

Cre contains two distinct domains—the N-terminal domain (NTD) and the C-terminal domain (CTD; **Fig. 1A**). Previous studies have shown that the NTDs and CTDs synapse on opposite sides of the DNA, positioning the two *loxP* sites in an antiparallel orientation within a nearly planar square (*29*, *35*, *37*, *51–56*). NTD synapsis is primarily mediated by reciprocal interactions between the αA helix of one NTD and the αE helix of the neighboring NTD, whereas CTD synapsis primarily occurs through insertion of the C-terminal tail (αN) of one CTD into a hydrophobic pocket of the adjacent CTD. In the classical model, synapsis of both NTDs and CTDs creates a favorable environment for the first GC-strand exchange and Holliday-junction formation, and a subtle isomerization of the HJ then promotes the second AT-strand exchange. Consistent with this model (*2*, *4*, *52*), both Open-X structures display NTD and CTD synapsis (**Fig. 1C**).

We found, however, that NTDs desynapse during HJ isomerization, consistent with previous biochemical evidence that mutations at residues involved in NTD synapsis do not abolish Holliday junction resolution (*26*, *36*). Specifically, NTD synapsis was observed only in the Open-X structures. It was absent from the Iso-X and H-shape structures, as well as from the Close-X 2D class (**Fig. 1B, 1C**, and **fig. S3**). SDS-PAGE confirmed that Cre remained intact before and after the reaction (**Fig. 1E)**, ruling out proteolysis. These data suggest that NTDs may become dissociated from DNA in the Close-X, Iso-X, and H-shape states, which are stabilized primarily by CTD synapsis and CTD-DNA interaction **(fig. S5**).

Because HJs are dynamic and can undergo branch migration and isomerization (*60*, *61*), we hypothesized that HJ formation after the first strand exchange promotes NTD desynapsis and release from DNA. This idea is supported by the structural transitions from Open-X to Close-X and then to Iso-X (**Movie S2**). After HJ formation, the melted DNA reanneals in Close-X. This reannealing creates steric clashes between the bound NTDs and the DNA strands (**fig. S6**). In Iso-X, the two synapsed DNA strands lie close together in the central spacer, suggesting that the Iso-X conformation represents an isomerized HJ (**Fig. 1C**).

To test whether Iso-X is an isomerized HJ capable of undergoing the second strand exchange, we reacted wild-type Cre with a previously reported synthetic HJ substrate (*36*) in which one pair of *loxP* strands was pre-exchanged and the other remained intact (**Fig. 2A**). If Iso-X is the isomerized HJ, the wild-type reaction should exhibit Iso-X-like structures but be enriched for the H-shape product. By contrast, the inactive K201A mutant, which cannot catalyze strand exchange, should leave Iso-X as the dominant conformation. This is exactly what we observed. In the wild-type reaction, 68.9% of tetrameric complexes were H-shape, whereas only 2.3% were Iso-X (**Fig. 2B**). In the K201A reaction, 80.4% were Iso-X and only 0.8% were H-shape. The remaining complexes adopted Open-X and Close-X states. These results corroborate the previously reported highly dynamic nature of the HJ (*26*), and confirm that Iso-X is an isomerized HJ that can be converted into the H-shape product.

**Fig. 2.**
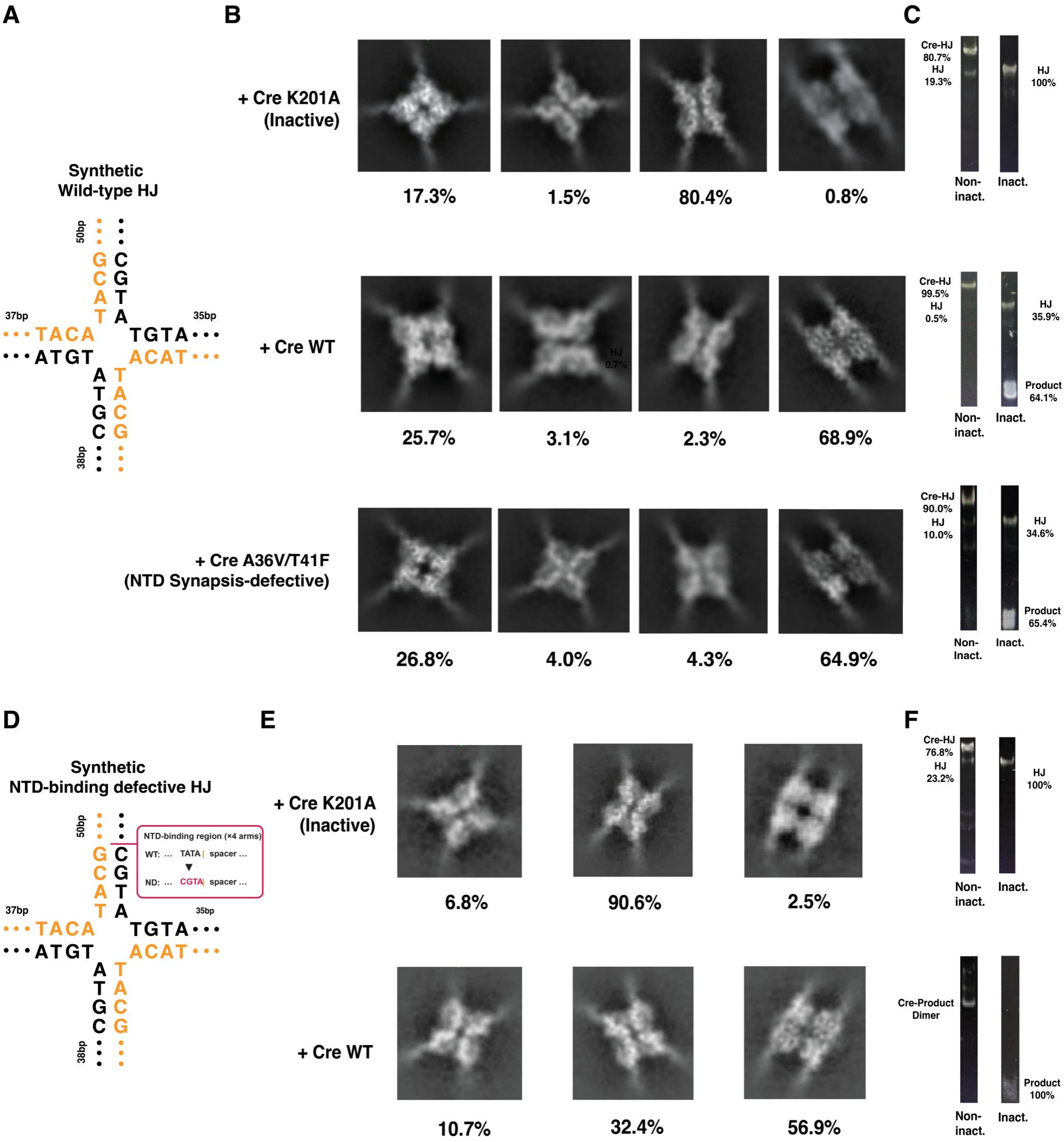
Iso-X is an NTD-desynapsed HJ isomer capable of undergoing second strand exchange to form the H-shape product. **(A & D)** Sequences of the wild-type synthetic Holliday junction, WT-HJ (A), and synthetic NTD-binding-defective HJ mutant ND-HJ (D). We constructed these synthetic HJs by annealing four complementary DNA oligonucleotides, each containing a single strand of *loxP* sites. Both substrates mimic HJ intermediates after first-strand exchange. Only spacer-region sequences are shown; GC strands are highlighted in orange and AT strands in black. In ND-HJ, the TATA NTD-binding sites in the left and right half-sites of WT-HJ were replaced with CGTA and TAGC, respectively, and are highlighted in red. **(B & E)** 2D classification of the recombination mixture containing Cre K201A, wild-type Cre, or A36V/T41F with WT-HJ (B) or ND-HJ (E). We performed 2D classification using the collected particles for each sample and calculated the frequency of each conformation, indicated below each class average, by dividing the number of particles assigned to that conformation by the total number of tetrameric particles (**Methods**). **(C & F)** Native PAGE analysis of DNA species in the reaction mixtures of K201A, Cre or A36V/T41F with WT-HJ (C) or ND-HJ (F). We incubated 24 μM Cre, K201A or A36V/T41F with 4 μM synthetic HJ substrates at 37 °C for 1 hour. We sampled 5 μL of the mixture without inactivation (left lane) or with heat inactivation at 75℃ for 15min (right lane) to perform EMSA. The band corresponding to the Cre–HJ complex is shown on the left, while the bands representing the HJ substrate and the resolved DNA products after protein dissociation by heat inactivation are shown on the right. The relative frequencies of the Cre–HJ complex and DNA species are indicated adjacent to their corresponding bands.

This model also implies that NTD desynapsis is required before the second strand exchange. Consistent with this hypothesis, previous biochemical assays suggested that AT-strand exchange can occur in synapsis-defective Cre mutants*^43^*. To test whether the second exchange can proceed without NTD synapsis, we used the NTD-synapsis-defective mutant A36V/T41F (*30*, *62*, *63*) on either normal *loxP* substrate (**Fig. 1A**) or the synthetic HJ substrate. The A36V and T41F mutations disrupt critical αA-mediated NTD-NTD interactions and abolish NTD synapsis, thereby preventing the first strand exchange (*62*, *63*). As expected, the mutant formed only NTD-desynapsed H-shape structures on the normal *loxP* substrate and failed to produce NTD-synapsed Open-X or other tetrameric complexes (**fig. S7A**). A linear reporter containing two oppositely oriented *loxP* sites, together with qPCR-based analysis, confirmed that the mutant lacked recombination activity (*62*, *63*), whereas wild-type Cre catalyzed the reaction efficiently (**fig. S7B-D**). In contrast, the mutant reacted with the synthetic HJ substrate to produce multiple tetrameric conformations, including Open-X, Close-X, Iso-X, and a dominant H-shape population (64.9%; **Fig. 2B)**. Notably, Open-X complexes in the A36V/T41F–HJ mixture most likely represent NTD-bound but desynapsed HJs **(Fig. 2B)**. After heat inactivation, 65.4% of the HJ substrate had been converted into resolved DNA products **(Fig. 2C),** showing that second-strand resolution can occur without NTD synapsis.

Notably, the formation of Open-X in A36V/T41F – HJ mixture despite defective NTD synapsis (**Fig. 2B)** suggests that NTD–DNA interactions may support this conformation without requiring intact NTD–NTD synapsis. To further distinguish the contributions of NTD–DNA binding and NTD–NTD synapsis to the second strand exchange, we designed a synthetic NTD-binding-defective HJ mutant, HJ-ND, by replacing the NTD-binding site TATA on the left and right half-sites of the normal HJ with CGTA, respectively (**Fig. 2D**). These substitutions should disrupt the interaction between αB of NTD and *loxP*. Indeed, when the mutant substrate was incubated with inactive K201A, almost all particles were Iso-X (90.6%; **Fig. 2E**) and no NTD-binding particle was observed (Open-X). After heat inactivation, almost of the HJ substrate remain unresolved (**Fig. 2F).** In contrast, wild-type Cre converted HJ-ND into the H-shape state (56.9%), with the remainder distributed among Iso-X (32.4%) and Close-X (10.7%; **Fig. 2E**). After heat inactivation, near all of the HJ-ND substrates had been converted into resolved DNA products (**Fig. 2F)**, showing that second-strand resolution can occur without NTD binding to DNA. These results indicate that wild-type Cre can resolve HJ-ND into recombined products, showing that NTD binding is not required for the second strand exchange.

Moreover, PAGE further confirmed the exceptional stability of the tetrameric complexes formed during the wild-type Cre reaction with the synthetic HJ. The complexes remained tetrameric for 1 h, with no detectable free DNA or other Cre-*loxP* species (Fig. 2C). This finding is consistent with the known formation of highly stable Cre-product complexes that are refractory to dissociation, thereby preventing further rounds of recombination (*26*, *27*). After heat inactivation, 64.1% of the Cre-HJ complexes were converted into resolved DNA products, whereas no product formed in the K201A control. These results indicate that the Cre-product complex is kinetically stable and allows Cre to remain bound to the recombined DNA.

Together, these findings suggest that HJ isomerization following the first strand exchange is accompanied by NTD desynapsis and NTD dissociation from DNA, potentially through steric constraints associated with HJ rearrangement, thereby facilitating the second strand exchange.

### CTD synapsis generates GC→AT and AT→GC H-shape intermediates

To examine the order of Open-X, Close-X, Iso-X, and H-shape complexes along the recombination pathway, we performed reactions with the catalytically inactive mutant K201A on the wild-type *loxP* substrate. Because K201A cannot cleave DNA, we expected Open-X, the state preceding the first strand exchange, to accumulate. Instead, H-shape dominated the reaction, accounting for 88.7% of tetrameric complexes, whereas Open-X accounted for only 11.3% (**Fig. 3A).** This unexpected distribution suggests that H-shape can form before strand exchange occurs, either as a misassembled intermediate or as a precursor poised for NTD association on DNA and conversion into Open-X. This behavior is explained by the intrinsic asymmetry of *loxP*. The 8-bp spacer (5’-GCATACAT-3’) is flanked by two identical inverted Cre-binding half-sites, but the 5’ and 3’ sides are not functionally equivalent (**Fig. 1A)**. As a result, CTD binding can produce two distinct dimers. In the GC→AT conformation, the αN tail from the GC-side CTD inserts into the hydrophobic pocket of the AT-side CTD. In the AT→GC conformation, the orientation is reversed. Two GC→AT dimers, or two AT→GC dimers, can pair to form GC→AT or AT→GC tetrameric H-shape complexes, respectively, with the two *loxP* sites aligned in the favored antiparallel orientation (**Fig. 3B)**. By contrast, pairing a GC→AT dimer with an AT→GC dimer would generate a complex in which the two *loxP* sites align in the disfavored parallel orientation (**fig. S8B**), with this antiparallel geometry and would instead require a parallel arrangement. Consistent with this geometric constraint, only 1 of 31 tetrameric complexes observed experimentally adopted a parallel configuration (**fig. S8C**). Consistent with previous proposals that parallel Cre-*loxP* synaptic assemblies are energetically unfavorable (*35*, *64*, *65*), these observations suggest that mixed tetramers containing one GC→AT dimer and one AT→GC dimer rarely form and contribute negligibly to the overall tetramer population.

**Fig. 3.**
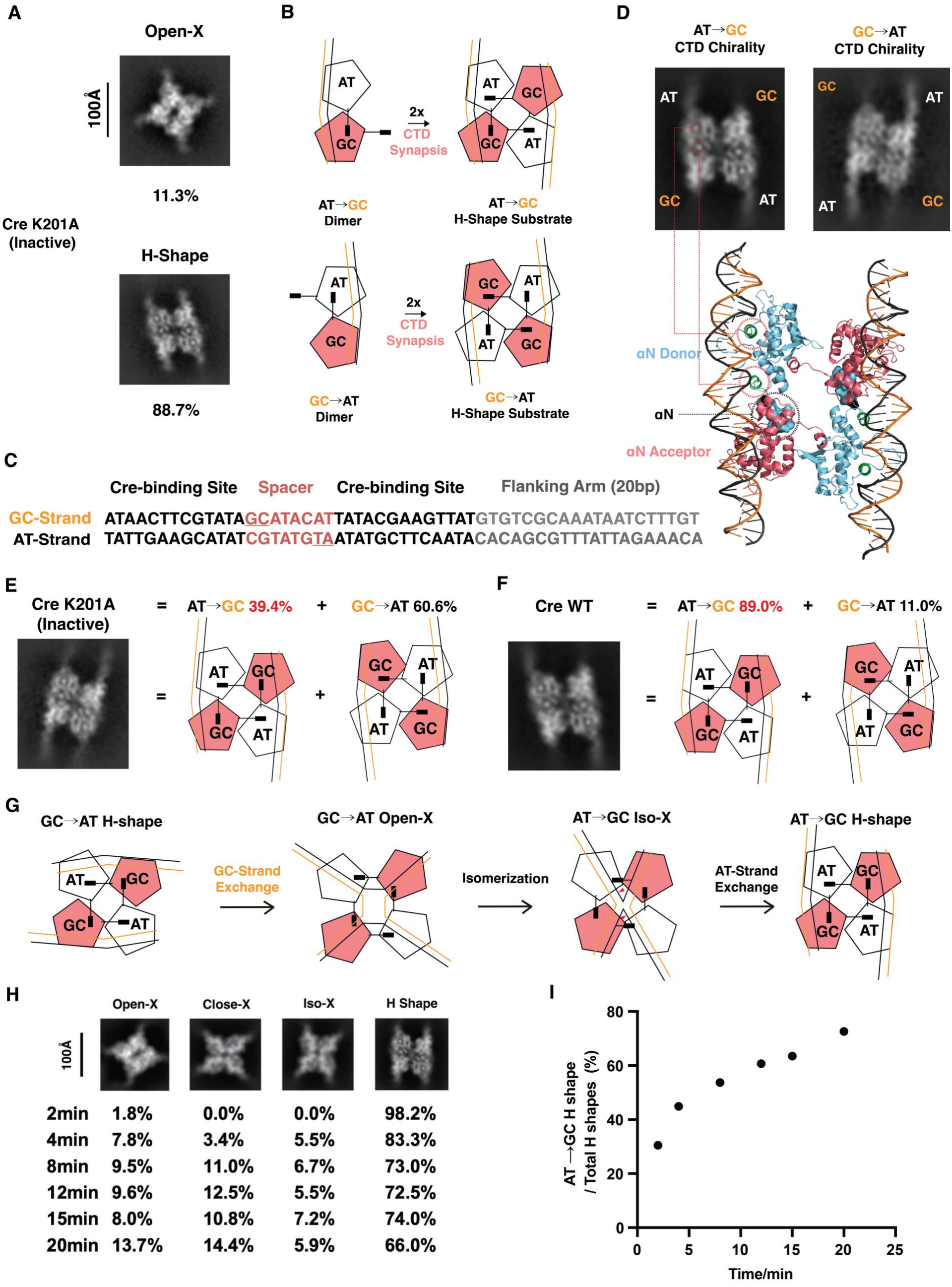
CTD synapsis produces both AT→GC and GC→AT H-shape intermediates. **(A)** The Cre K201A-*loxP* reaction mixture contains both Open-X and H-shape structures. We performed 2D classification of tetrameric complexes using 23,389 particles collected from the reaction solution. **(B)** CTD synapsis dictates the formation of either GC→AT or AT→GC tetrameric H-shape complexes. The CTD of a protomer is colored red and labeled “GC” when it binds to the Cre-binding half-site adjacent to the GC side of the spacer, or it is colored white and labeled “AT” when it binds to the Cre-binding half-site near the AT side of the spacer. Each black rectangular tail represents αN from the CTD. **(C)** Sequence of the *loxP* 0-20 substrate. This *loxP* 0-20 substrate contains a flanking arm (grey) consisting of 20 random base pairs on the AT side of the wild-type *loxP* site, with no additional bases on the GC side. **(D)** A schematic illustration shows how the assembly chirality of Cre tetramers can be inferred from 2D classification of tetramer particles. Within the 2D images of H-shape complex (top), two out of four protomers each has two identifiable α-helices of the CTD — αJ and αM (green, bottom). The CTD with identifiable αJ and αM serves as αN donor by inserting its C-terminal αN (blue surface) into the hydrophobic pocket of another CTD on the same DNA molecule. In the AT→GC configuration (left), one CTD bound to the AT side inserts its αN into the hydrophobic pocket of another CTD bound to the GC side. In the GC→AT configuration (right), the CTD bound to the GC side inserts its αN into the hydrophobic pocket of another CTD bound to the AT side (see text for the detailed explanation). **(E & F)** Frequencies of AT→GC and GC→AT H-shape complexes in K201A (E) and wild-type Cre (F) reaction solutions. We estimated the frequencies of AT→GC and GC→AT H-shape tetramers by calculating the grayscale intensity (electron density) of the DNA arms from H-shape 2D class averages, based on 68,972 particles from K201A reaction mixture and 50,348 particles from wild-type reaction mixture (**fig. S9**; also **Methods**). Note that the 2D class averages in panels E and F were mirror-flipped to maintain a consistent top-down orientation, as seen in panel D. **(G)** Schematic illustration of the proposed recombination mechanism based on sequential strand exchange and CTD assembly orientation. The GC→AT H-shape substrate complex transitions into GC→AT Open-X, followed by GC-strand exchange, HJ isomerization and AT-strand exchange, ultimately yielding the AT→GC H-shape conformation. NTDs are not shown. **(H)** Time-resolved distributions of Open-X, Close-X, Iso-X, and H-shape complexes during recombination. Wild-type Cre was incubated with *loxP* 0-20 (40 ng/μL) at 20 °C and a 6:1 Cre:*loxP* ratio. Aliquots were vitrified immediately after reaction and analyzed by cryo-EM particle classification. **(I)** Fraction of AT→GC complexes among all H-shape particles at each time point in panel H.

To determine whether GC→AT and AT→GC H-shape conformations coexist in the K201A reaction mixture, we designed a *loxP* 0-20 substrate containing a 20-bp flanking arm only on the AT side (**Fig. 3C)**. In H-shape 2D class averages, two CTD helices, αJ and αM, appear as a pair of identifiable density “dots” (**Fig. 3D**). Because the flanking arm is on the AT side, this marker allows the H-shape conformation to be assigned. If the marker is located in the CTD closer to the flanking arm, that CTD lies on the AT side and donates its αN to the CTD on the GC side, yielding an AT→GC conformation. If the marker is located farther from the flanking arm, the complex adopts the GC→AT conformation. As expected, the K201A reaction mixture contained both orientations, with 60.6% GC→AT and 39.4% AT→GC (**Fig. 3E** and **fig. S9**).

In the wild-type Cre reaction on *loxP* 0-20, the AT→GC conformation dominated, accounting for 89.0% of H-shape complexes, whereas GC→AT accounted for only 11.0% (**Fig. 3F)**. This shift is consistent with conversion of the GC→AT substrate complex into the AT→GC product complex during recombination. Specifically, the GC→AT complex must pass through Open-X, Close-X, and Iso-X before reaching the final AT→GC product **(Fig. 3G).** By contrast, the AT→GC complex likely enters the pathway less efficiently, because it must first adopt the AT-synaptic Open-X state, which is less favorable for first-strand cleavage (**Fig. 1D)**. Accordingly, the AT→GC population in the wild-type reaction likely contains both Cre-substrate and Cre-product complexes. Comparing the K201A and wild-type distributions suggests that approximately half of the H-shape particles in the wild-type sample correspond to Cre-product complexes (89.0% - 39.4% = 49.6%; **Fig. 3E,F** and **fig. S9**). Together, these results indicate that the GC→AT H-shape complex is an active pre-recombination intermediate that can proceed to the AT→GC product, whereas the AT→GC H-shape complex is a less active or inactive intermediate that converts less efficiently.

To obtain time-resolved evidence for this sequential transition, we incubated wild-type Cre with *loxP* 0-20 at 20 °C and vitrified samples at different time points for cryo-EM analysis. At 2 min, H-shape complexes accounted for 98.2% of particles, whereas Open-X represented only 1.8%, and Close-X and Iso-X were not detected. By 20 min, the H-shape population had fallen to 66.0%, while Open-X, Close-X, and Iso-X had risen to 13.7%, 14.4%, and 5.9%, respectively (**Fig. 3H)**. Thus, the fraction of X-shaped intermediates increased from 1.8% to 34.0%, consistent with progressive entry of H-shape complexes into the recombination pathway. More importantly, within the remaining H-shape population, the fraction of AT→GC complexes increased from approximately 31% at 2 min to 73% at 20 min, accompanied by a corresponding decrease in GC→AT complexes (**Fig. 3I**). This time-dependent redistribution provides direct population-level evidence that Cre-mediated recombination is accompanied by a CTD conformational switch from GC→AT to AT→GC.

### Cre and *loxP* preferentially assemble into GC→AT rather than AT→GC Open-X

Because NTD binding to *loxP* is likely required for NTD synapsis, and NTD synapsis in turn promotes the transition from H-shape to Open-X, we hypothesized that NTDs in the active GC→AT H-shape complex would bind *loxP* more readily than those in the inactive or less active AT→GC H-shape complex. To test this idea, we incubated the synapsis-defective mutant A36V/T41F, which abolishes NTD synapsis but does not affect NTD binding to loxP (*30*, *63*, *66*), with the *loxP* 0-20 substrate and analyzed the complexes by cryo-EM. As expected, both GC→AT and AT→GC H-shape complexes were detected, with GC→AT being more abundant than AT→GC (69.0% versus 31.0%; **Fig. 4A)**. However, NTDs were not visible in either class (**fig. S7A)**, possibly because exposure to the air-water interface during vitrification weakened NTD-*loxP* contacts and caused partial NTD dissociation. Cryo-electron tomography supports this interpretation, as many particles clustered near the air-water interface, whereas addition of 0.5% OG substantially reduced this behavior (**fig. S10A**).

**Fig. 4.**
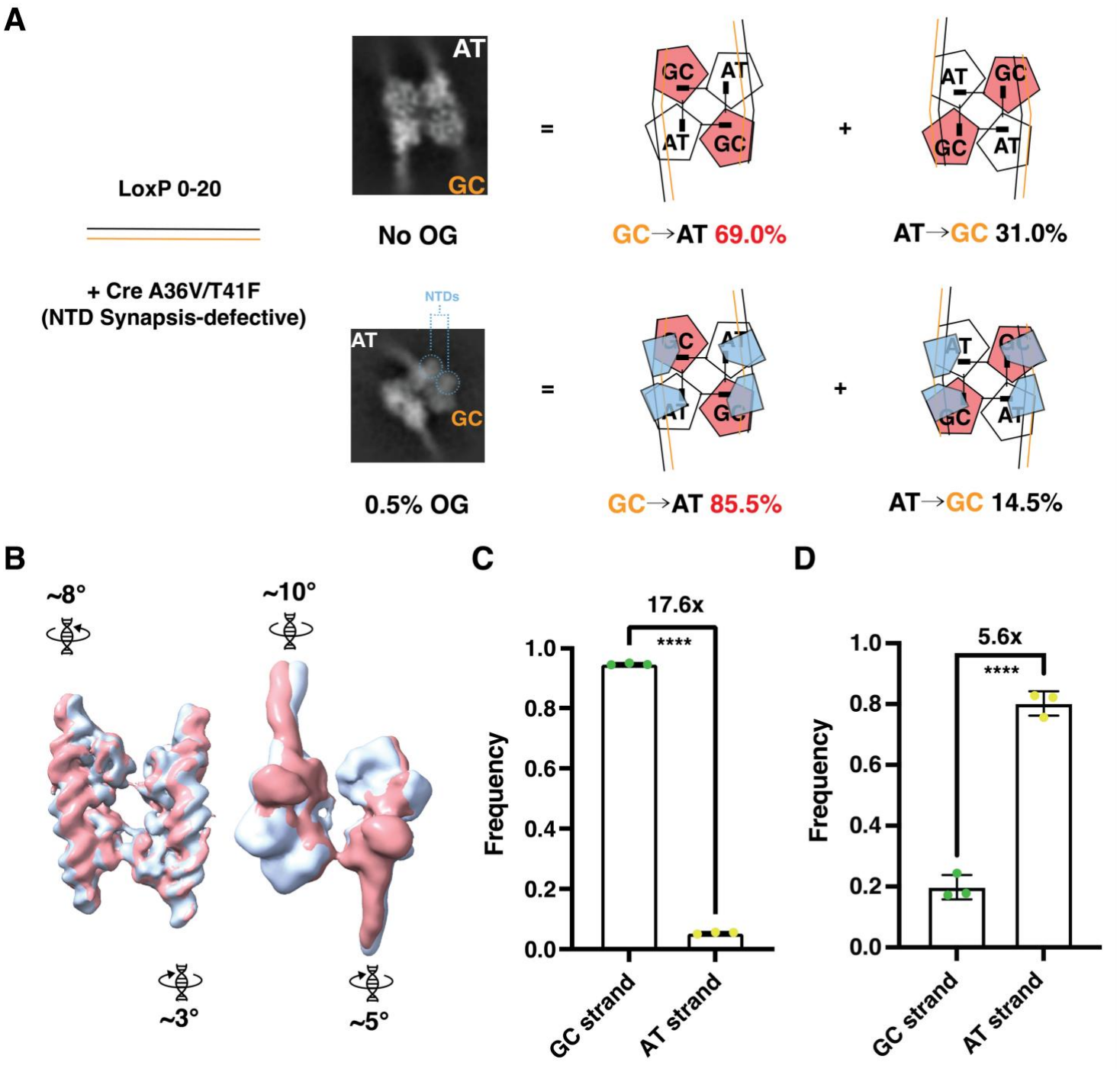
First-strand exchange favors GC strands, whereas second-strand exchange favors AT strands. **(A)** NTDs from GC→AT H-shape tetramers bind *loxP* more readily than NTDs from AT→GC H-shape tetramers. We incubated 24 μM NTD-synapsis-defective A36V/T41F Cre with 4 μM *loxP* 0-20 substrate at 37 °C for 1 h. We prepared samples for cryo-EM in the absence (top) or presence (bottom) of 0.5% OG, yielding 140,518 and 8,450 particles, respectively. We inferred the frequencies of GC→AT and AT→GC H-shape tetramers from the grayscale intensity (electron density) of DNA arms in H-shape 2D class averages (**fig. S9**; **Methods**). **(B)** 3D variability analysis of H-shape complexes revealed continuous inward rotation of the *loxP* duplexes in Cre-*loxP* complexes without (left) or with (right) bound NTDs. The analysis included 473,194 particles from the wild-type Cre reaction mixture and 4,514 particles from the A36V/T41F reaction mixture (**Methods**). The blue and red structures represent the two terminal conformations in the variability trajectory, which also includes intermediate states. The rotation angle between the terminal states is indicated above or below each *loxP* duplex. **(C)** Relative frequencies of first-strand exchange on the GC and AT strands. We incubated a 1:1 molar mixture of *loxP* S1 and *loxP* S2 (4 μM total; **Table S3)** with 24 μM wild-type Cre at 22 °C for 1 h to generate HJ intermediates. We then treated the reaction mixture with 0.1% SDS and 2 mg/mL proteinase K at 50 °C for 20 min to remove Cre. After gel purification, we quantified exchanged GC and AT strands by qPCR (**fig. S13A-C; Methods)**. **(D)** Relative frequencies of second-strand exchange on the GC and AT strands during HJ resolution. We incubated the synthetic NTD-binding-defective HJ substrate ND-HJ-q (4 μM total; **Table S3** and **fig. S13D**) with 24 μM NTD-synapsis-defective Cre mutant A36V at 37 °C for 1 h to allow HJ resolution. We removed Cre with 0.1% SDS and 2 mg/mL proteinase K at 50 °C for 20 min and quantified exchanged GC and AT strands by qPCR (**fig. S13D&E**; **Methods**). For panels C & D, we calculated frequencies from triplicate measurements by dividing the concentration of each exchanged strand by the total concentration of exchanged strands.

We therefore added 0.5% OG during sample preparation to better capture NTD-bound H-shape particles. OG likely reduced interfacial exposure, although it may also destabilize NTD-unbound H-shape complexes by perturbing hydrophobic CTD-CTD interactions. Consistent with this possibility, increasing OG concentrations markedly reduced the fraction of NTD-unbound H-shape particles in the recombination mixture of wild-type Cre and *loxP* substrates (**fig. S10B-E**). These observations suggest that H-shape complexes may predominantly adopt an NTD-bound conformation in solution, whereas the NTD-unbound H-shape population observed by cryo-EM may be at least partly attributable to interface-induced NTD dissociation during vitrification. Consistent with this hypothesis, nearly no NTD-unbound H-shape complexes were detected with 0.5% OG (**fig. S11**). Moreover, 85.5% of NTD-bound H-shape tetramers adopted the GC→AT configuration, whereas only 14.5% adopted the AT→GC configuration (**Fig. 4A)**. Assuming that OG does not differentially affect the stability or visualization of the two H-shape configurations, this enrichment suggests that NTD occupancy is favored in the GC→AT state, with an apparent relative enrichment of approximately 2.6-fold compared with the AT→GC state (85.5%/14.5% × 31.0%/69.0%). This conclusion is consistent with previous studies showing that GC-synaptic complexes with GC→AT conformation form more readily than those with AT→GC conformation (*26*, *30*, *32*, *34*, *37*, *51*, *54*, *58*).

Although the H-shape conformations captured by cryo-EM may be influenced by air–water interface effects, particularly through disruption of NTD–DNA interactions, they may nevertheless represent transient intermediates along the recombination pathway. In solution, H-shape complexes may predominantly adopt an NTD-bound conformation, which could serve as a precursor to Open-X formation. Stable binding of NTDs to *loxP* may facilitate NTD synapsis and the subsequent transition from H-shape to Open-X. Before recombination, the GC→AT H-shape complex may undergo NTD binding and synapsis to form GC→AT Open-X (GC-synaptic), whereas after recombination, the AT→GC H-shape product complex may similarly undergo NTD rebinding and transition into AT→GC Open-X (AT-synaptic). Thus, H-shape-to-Open-X transitions may occur in both substrate and product complexes.

To explore how H-shape complexes might transition into Open-X, we examined the conformational flexibility of the H-shape structures. The linker between αN and the rest of Cre is highly flexible (*67*), potentially allowing the two DNA duplexes in H-shape to move inward. Consistent with this flexibility, 3D variability analysis revealed approximately 0–8° of inward rotation in NTD-unbound H-shape tetramers and approximately 0–10° in NTD-bound H-shape tetramers (**Fig. 4B; Movie S3 and 4**).

We further modeled the transition from the GC→AT H-shape tetramer to the GC→AT Open-X tetramer by comparing the two structures and possible intermediate conformations. First, NTDs bind to the *loxP* sites. Then, inward rotation of each DNA duplex by approximately 52° enables αA–αE interactions between NTDs on different *loxP* molecules (steps I and II in **fig. S12A**; **Movie S3**). These intermolecular αA–αE interactions may then promote αE–αA interactions between neighboring NTDs on the same *loxP* molecule (steps II and III). Cooperative assembly of all four NTDs bends the DNA by approximately 83° and generates the Open-X conformation (**steps III and IV in fig. S12A**; **Movie S4**). This model is consistent with previous MD simulations suggesting that αA acts like a molecular wiper blade, interacting with αE to complete NTD synapsis (*68*).

Together, these observations and structural modeling suggest that H-shape may represent a transient conformational state accessible both before and after recombination. NTD binding and subsequent synapsis may facilitate the transition from GC→AT H-shape to GC→AT Open-X before recombination, while analogous NTD rebinding may allow the AT→GC H-shape product complex to adopt AT→GC Open-X after recombination.

### First-strand exchange favors GC-strands, whereas second strand exchange favors AT-strands

The GC→AT Open-X conformation derived from the GC→AT H-shape structure corresponds to the previously reported GC-synaptic complex, in which the GC strand adopts a cleavage-competent geometry (*37*) (**fig. S4B**). By contrast, the AT→GC Open-X conformation, derived from H-shape Cre-substrate complexes, is AT-synaptic. In this state, the cleavage sites are too far from the catalytic residue Y324 to support efficient AT-strand cleavage (**Fig. 1D).** This is consistent with prior evidence that recombination is initiated on the GC strands (*30*, *32–35*, *37–39*, *59*). To quantify this preference, we prepared two *loxP* substrates carrying unique 5′ overhangs on either the GC or AT strand (**fig. S13A**), incubated them at equimolar ratios with wild-type Cre, and purified the Holliday junction intermediates formed after the first strand exchange (**fig. S13B**). qPCR with overhang-specific primers showed that 94.6% of exchanged HJs contained the GC-derived exchanged strand, whereas only 5.4% contained the AT-derived exchanged strand (**Fig. 4C and fig. S13A-C**).

Previous work indicates that HJ resolution shows the opposite strand preference, with second-strand exchange occurring preferentially on the AT-strand (*32–35*, *69*, *70*). To test this directly, we prepared a synthetic HJ substrate, ND-HJ-Q, in which one *loxP* strand was pre-exchanged and the other remained intact. As in ND-HJ, the TATA NTD-binding box was mutated to CGTA for preventing Open-X formation. Two of the four strands carried unique 5′ overhangs that distinguish GC- from AT-strand exchange (**fig. S13D**). We incubated ND-HJ-Q with the A36V mutant, which cannot form NTD synapsis, to prevent the resolved products from entering a new round of first-strand exchange. In principle, A36V can resolve the HJ substrate either through AT-strand exchange in the AT→GC Iso-X state or through GC-strand exchange in the GC→AT Iso-X state (**fig. S13D**). qPCR with overhang-specific primers showed that 84.6% of HJs underwent AT-strand exchange, whereas only 15.4% underwent GC-strand exchange (**Fig. 4D** and **fig. S13E**). These results confirm that second-strand exchange preferentially occurs on the AT strand, corresponding to the AT→GC Iso-X state. Combining the first-strand preference for GC strands with the second-strand preference for AT strands gives an estimated ∼96:1 overall preference for completing recombination through the GC→AT H-shape pathway over the AT→GC H-shape pathway (94.6%/5.4% × 84.6%/15.4%).

This bias likely reflects the intrinsic asymmetry of the *loxP* spacer. The AT side is more deformable than the GC side because of lower base-pairing energy and fewer hydrogen bonds, which may favor bending toward the AT-rich side in the GC→AT configuration (*32*, *35*, *39*, *67*, *71*). Consistent with this idea, comparison of the AT→GC Open-X noncleavage complex identified here with the GC→AT Open-X pre-cleavage K201A complex reported previously (*4*) shows greater bending, twisting, and relative protomer rotation in the GC→AT configuration (**Fig. 5A,B**). The *loxP* duplexes bend to −80.1° in GC→AT versus +76.8° in AT→GC, twist by −25.0° versus +19.4°, and rotate relative to the intra-loxP protomers by −103.5° versus +96.4° (Fig. 5A,B). These structural differences promote the interaction in the GC→AT configuration (*4*, *51*, *68*) (**Fig. 5C**), which positions Y324 within 4 Å of the GC-strand cleavage sites and is therefore compatible with catalysis (3.8–3.9 Å) (*37*). In the AT→GC configuration, this interaction is absent and Y324 remains too far from the AT-strand cleavage sites for efficient cleavage (4.6–5.9 Å; fig. S13H). Similar features are present in our GC→AT Open-X HJ, indicating that this structure likely captures a state immediately after the first strand of cleavage and exchange (**fig. S13G**).

**Fig. 5.**
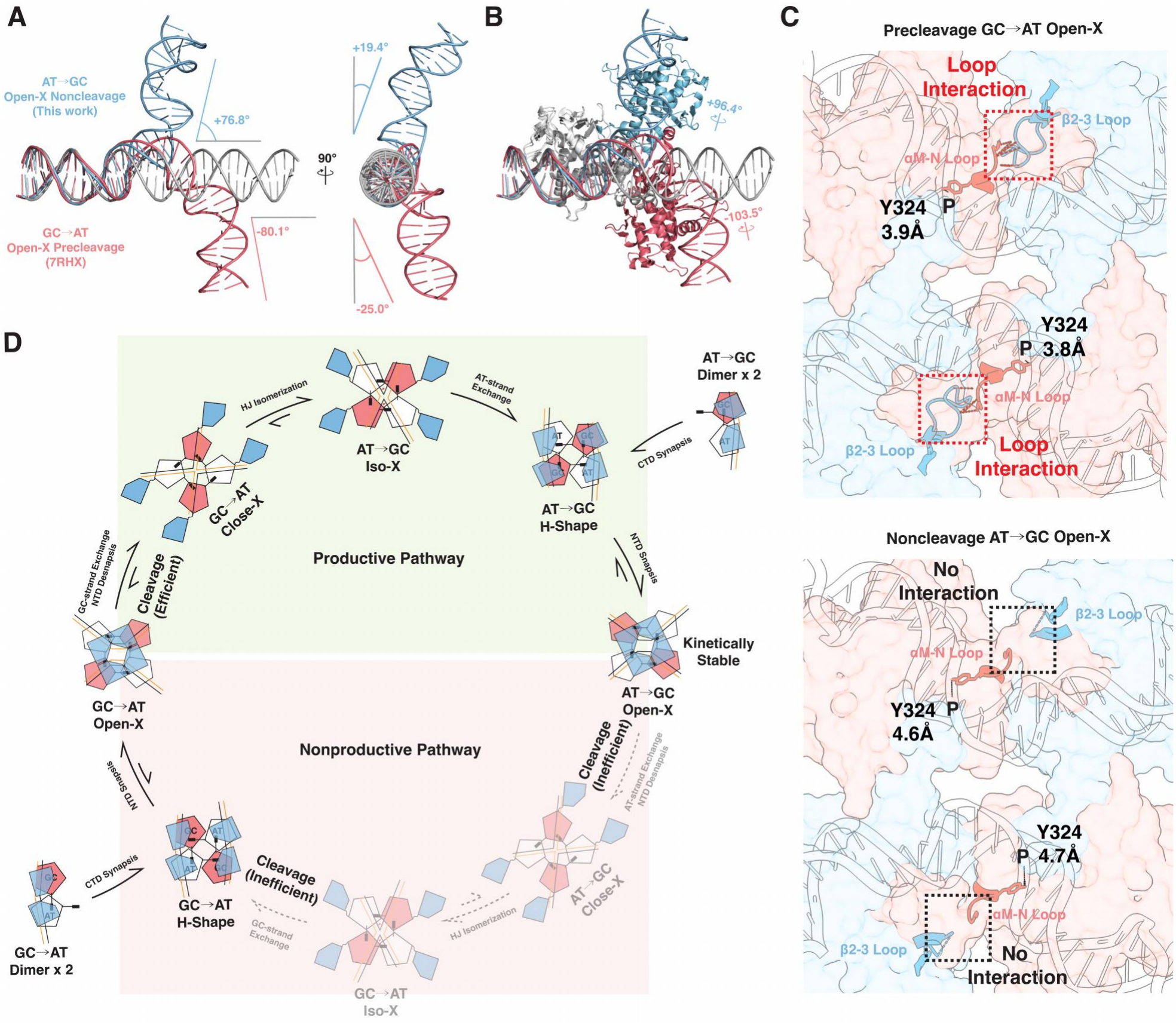
The asymmetry of the *loxP* spacer dictates the productive and nonproductive recombination pathways. **(A)** DNA exhibits a more pronounced bend and twisting in the opposite direction in the GC→AT Open-X configuration than in the AT→GC Open-X configuration. We aligned the *loxP* duplexes of the two structures to the unbent *lox*P duplex based on the 13-bp Cre-binding site on the GC side and then measured their bending and twisting angles using PyMOL. The right panel indicates a 90° rotation of the view shown in the left panel. Protractor icons in both panels indicate the DNA bending and twisting angles calculated from the respective structures, as defined in the color legend. **(B)** The relative rotation angles are larger between the intra-*loxP* protomers in the GC→AT Open-X configuration compared to the AT→GC Open-X configuration. We aligned the *loxP* duplexes of the two structures as described in panel A and measured the relative rotation degrees between the centroids of the intra-*loxP* protomers using PyMOL. The horizontal DNA double helix in panels A & B represents the unbent *loxP* duplex in the absence of Cre protomer binding. **(C)** The interaction between the intra-*loxP* protomers via the αM-N and β2-3 loops positions the catalytic residue Y324 close to the cleavage site in the GC→AT Open-X configuration (left), whereas the absence of this interaction results in Y324 being positioned far from the cleavage site in the AT→GC Open-X configuration (right). The αM-N and β2-3 loops from the primed and inactive protomers are colored red and blue, respectively. Dashed lines between the αM-N and β2-3 loops indicate interactions (distance < 4 Å, highlighted by a dashed rectangle). The distance between the active site Y324 and the cleavage site is labeled below Y324. **(D)** Productive and non-productive pathways of Cre-*loxP* recombination. The top and bottom panels illustrate the productive and non-productive pathways, respectively. The blue pentagon represents NTD, while the red-filled and open pentagons indicate CTD bound to the Cre-binding half-site adjacent to the GC and AT sides of the spacer, respectively. Each black rectangular tail represents αN from the CTD. Solid long and short arrows indicate the favourable and unfavourable directions of reaction flow, respectively; dashed arrows denote steps that are difficult for the reaction to proceed. See text for details.

Together, these findings show that Cre-*loxP* recombination follows an ordered strand-exchange program: first-strand exchange occurs efficiently in GC→AT Open-X, whereas second-strand exchange occurs preferentially in AT→GC Iso-X. This sequential strand-exchange preference makes recombination through the GC→AT H-shape pathway approximately 96-fold more efficient than recombination through the AT→GC H-shape pathway.

### Productive and nonproductive recombination pathways

The above observations suggest that GC→AT H-shape Cre-substrate complexes recombine to form AT→GC H-shape Cre-product complexes more than 96-fold more efficiently than the reverse reaction. Consequently, a substantial fraction of substrate is likely trapped in the AT→GC H-shape state or inefficient AT→GC Open-X or GC→AT Iso-X.

We therefore propose that Cre-mediated recombination proceeds through a productive GC→AT pathway and a nonproductive AT→GC pathway (**Fig. 5D**). In the productive pathway, two GC→AT dimers assemble into a GC→AT H-shape Cre-substrate complex through CTD synapsis. NTD binding to *loxP* then promotes NTD synapsis and formation of the GC-synaptic Open-X conformation, which initiates first-strand exchange. This is followed by NTD desynapsis, Close-X formation, isomerization to the AT→GC Iso-X state, and second-strand exchange. The resulting AT→GC H-shape product complex likely subsequently undergo NTD rebinding and re-synapsis to form the energetically favored AT→GC Open-X conformation, which resembles the initial Open-X state of the nonproductive pathway.

Although the AT→GC H-shape product complex may undergo NTD rebinding and synapsis to form the AT→GC Open-X conformation, this AT-synaptic state is inefficient at initiating first-strand exchange, potentially owing to the greater distance between the catalytic Y324 residue and the AT-strand cleavage site. Even if AT-strand exchange occurs and the resulting Holliday junction undergoes isomerization to the GC→AT Iso-X state, this intermediate may preferentially cleave the previously exchanged AT strands, reversing the first strand exchange rather than proceeding to GC-strand exchange. Consequently, the reaction tends to return to the AT→GC configuration instead of completing reverse recombination. Even if reverse recombination is completed and a GC→AT H-shape product complex is formed, this complex may readily undergo NTD rebinding and synapsis to regenerate the catalytically favorable GC→AT Open-X conformation, promoting another round of forward recombination and thereby limiting the accumulation of reverse-recombination products. Importantly, reverse recombination cannot bypass the initial strand-exchange step by proceeding directly through an NTD-desynapsed Iso-X intermediate, as Holliday junction formation requires an initial NTD-synaptic state capable of initiating strand exchange. Consistent with this requirement, the synapsis-defective A36V/T41F mutant failed to recombine normal *loxP* substrates and instead formed only H-shape complexes (**fig. S7**). Similarly, AT→GC H-shape substrate complexes assembled from two AT→GC dimers would encounter these kinetic barriers, resulting in inefficient net recombination through the nonproductive pathway.

Together, these findings suggest that four potential kinetic constraints contribute to the inefficient AT→GC pathway: unfavorable NTD binding or synapsis, inefficient initiation of AT-strand exchange, preferential reversal of AT-strand exchange at the HJ intermediate, and rapid re-entry of the resulting GC→AT product complex into the productive pathway. These constraints, together with competitive partitioning between productive and nonproductive conformations, may limit the net accumulation of recombination products. Consistent with this model, wild-type Cre-mediated inversion of a linear reporter containing oppositely oriented *loxP* sites reached only 36.7%, despite varying the Cre:*loxP* ratio and incubation time (**fig. S14**). This observation is also consistent with previous reports of incomplete Cre-mediated recombination (*24*, *26*, *49*, *50*).

### Improving recombination efficiency by enhancing the partitioning of the productive pathway

Our model suggests that editing efficiency is determined by the partitioning equilibrium between the productive GC→AT and nonproductive AT→GC pathways. To shift this balance toward productive recombination, we combined barcode-coupled high-throughput phenotyping with directed evolution in *E. coli* to identify Cre variants with increased net inversion at native *loxP* sites (**Fig. 6A)**. Each Cre variant was linked to a unique barcode and paired with an mDHFR inversion reporter. In the unflipped configuration, mDHFR was oriented opposite the constitutive promoter and was not expressed. Cre-mediated inversion reoriented mDHFR into the expressed direction, thereby increasing trimethoprim (TMP) resistance (*72*) (**Methods**).

**Fig. 6.**
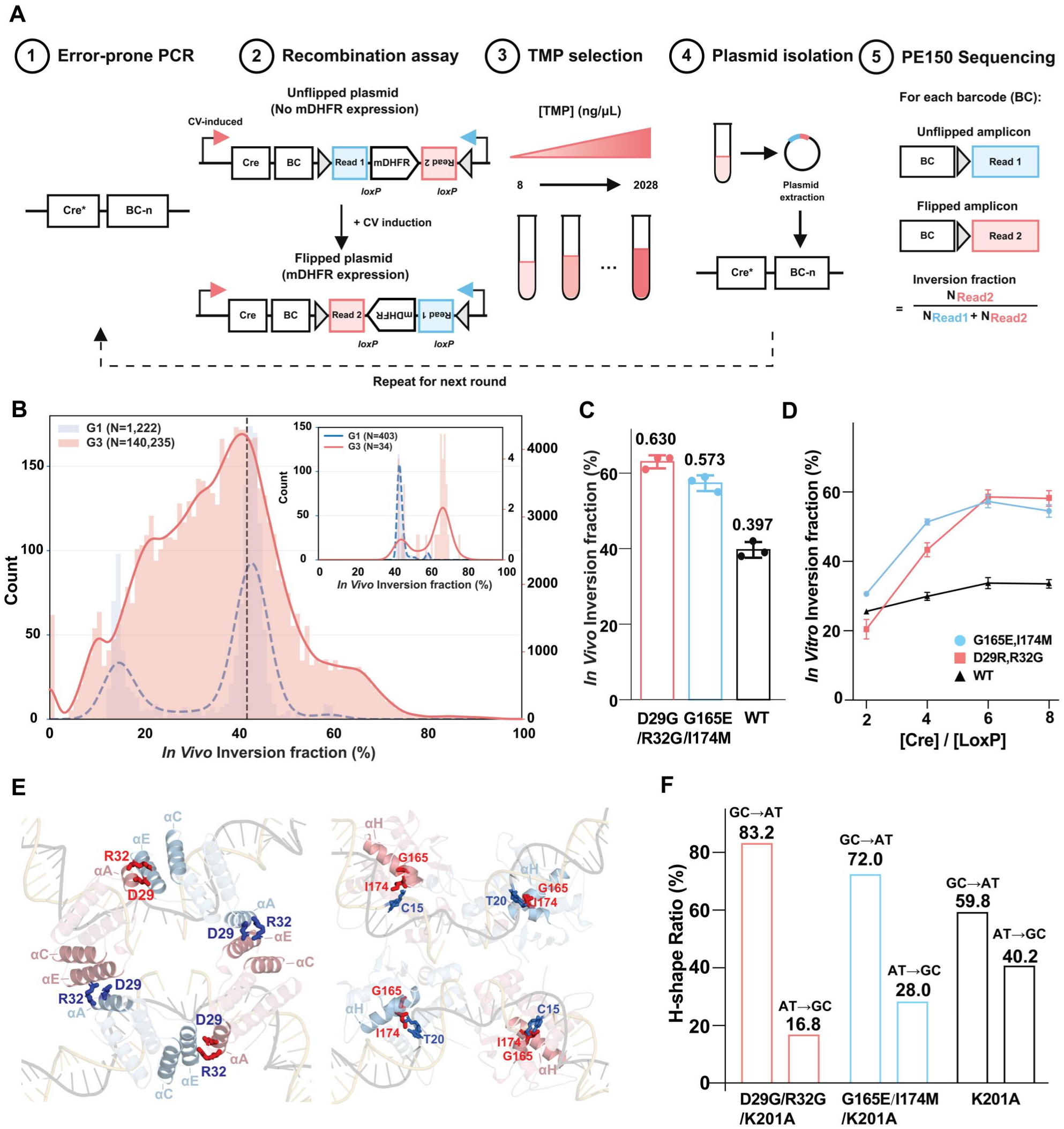
Enhancing productive-pathway partitioning through directed evolution to improve editing efficiency. **(A)** Directed evolution of Cre recombinase. We introduced random mutations into the Cre coding sequence by error-prone PCR and assigned each variant a unique DNA barcode. Cre-mediated inversion reoriented the mDHFR gene downstream of a constitutive promoter, enabling mDHFR expression and TMP resistance. TMP inhibits endogenous *E. coli* DHFR but has limited activity against mDHFR. We used Nanopore sequencing to link each Cre genotype to its barcode and PE150 sequencing to quantify recombination efficiency from flipped and unflipped reporter reads. The two reporter orientations differed by a diagnostic 5-bp sequence AACCG (read 1) or CTGTT (read 2; **Methods**). **(B)** Distribution of relative recombination efficiencies after three rounds of directed evolution. We corrected sample-to-sample variation by multiplying each variant’s inversion fraction by a sample-specific coefficient, calculated as the pooled mean WT inversion efficiency across all samples divided by the WT inversion fraction in that sample. We then averaged corrected values across available samples for each genotype. Histograms with 1-percentage-point bins show all genotypes from Generation 1 (blue; N = 1,222) and Generation 3 (light red; N = 140,235), and dashed blue and solid red curves show the corresponding kernel density estimates. The left and right y-axes indicate counts for Generations 1 and 3, respectively. The black dashed line marks the mean WT inversion fraction (41.8%). The inset shows variants significantly above WT with at least three independent measurements (Generation 1, N = 403; Generation 3, N = 34; P < 0.05, Benjamini-Hochberg-corrected one-sided t-tests). **(C)** Absolute *in vivo* inversion efficiencies of wild-type Cre and the D29G/R32G and G165E/I174M double mutants. We grew bacterial cultures overnight at 37 °C in LB medium containing 25 μg/mL kanamycin and 17 μg/mL chloramphenicol with shaking at 220 rpm. We diluted overnight cultures 1:100 into fresh LB medium with the same antibiotics and grew them at 37 °C with shaking at 220 rpm. When cultures reached an OD600 of approximately 0.6, we induced Cre expression with 1.5 μM crystal violet (CV) for 4 h. We then extracted plasmid DNA and quantified recombination efficiency by qPCR (**Methods**). **(D)** *In vitro* recombination efficiencies of wild-type Cre, D29G/R32G, and G165E/I174M. We incubated 4 μM loxS1+S2 substrate (**Table S3**; **Methods**) with different recombinase concentrations, corresponding to Cre:*loxP* ratios of 2:1 to 8:1, at 37 °C for 1 h. We quantified recombination efficiency by qPCR using three biological replicates (**Methods**). **(E)** Structural locations of the mutations in D29G/R32G (left) and G165E/I174M (right) in the wild type Cre-*loxP* Open-X complex. GC-side Cre subunits are red, and AT-side Cre subunits are blue; GC DNA strands are orange, and AT DNA strands are black. Resides D29/R32 (αA), and G165 (αH) and I174 (αG) are highlighted in sticks. αA helices and their interfacing αC and αE helices from the neighboring Cre subunit are labelled. Only the NTDs (left) and CTDs (right) are shown. The potential interacting nucleotides C15 and T20 with I174 are highlighted in blue (right). **(F)** Relative proportions of GC→AT and AT→GC H-shape complexes formed by Cre K201A, D29G/R32G/K201A, and G165E/I174M/K201A. We incubated 4 μM *loxP* 0-20 substrate with 24 μM of each recombinase at 37 °C for 1 h. We vitrified aliquots immediately after the reaction and quantified H-shape conformations by cryo-EM particle classification. The total particle numbers of these three mutants are 11781, 30773 and 51785.

In each round, the Cre library was diversified by error-prone PCR and recloned into a fresh reporter backbone initialized in the unflipped orientation. Approximately one amino acid substitution was introduced per Cre variant per generation. Libraries were selected across a nine-point TMP gradient from 8 to 2,048 ng/μL, with four biological replicates per condition. After three rounds of directed evolution, next-generation sequencing quantified the flipped and unflipped reporter orientations associated with each barcode, while Nanopore sequencing linked individual barcodes to their corresponding Cre genotypes. In total, we obtained flip ratios for 141,457 variants (**Fig. 6B)**. Among these high-flip variants, 437 mutants (n≥3) were significantly higher than wild type (P < 0.05, Benjamini-Hochberg-corrected one-sided t-tests; **Fig. 6B)**.

We selected two double mutants, D29G/R32G and G165E/I174M, for further analysis. Their *in vivo* inversion efficiencies were 0.630 and 0.573, respectively, representing >1.5-fold increases over wild-type Cre (**Fig. 6C)**. *In vitro* recombination assays using intermolecular *loxP* substrates showed that both mutants reached a maximum recombination efficiency of ∼60%, an 1.9-fold improvement over wild type (P < 0.05, Benjamini-Hochberg-corrected one-sided t-tests; **Fig. 6D**). D29 and R32 are located at the interface between Cre protomers, whereas G165 and I174 are located at the interface between *loxP* DNA and a Cre protomer (**Fig. 6E**). These structural locations suggested that the enhanced editing efficiency might result from altered formation of productive and nonproductive conformations through changes in protein-protein and protein-DNA interactions. To test this hypothesis, we introduced K201A into each mutant background. This substitution abolished catalysis while preserving the assembly of Cre–*loxP* complexes^37^. After incubation with the *loxP* 0–20 substrate, the fractions of productive GC→AT H-shaped complexes increased to 83.2% and 72.0% for the two variants, corresponding to 40% and 20% increases relative to wild type, respectively. In contrast, the fractions of nonproductive AT→GC complexes decreased accordingly (**Fig. 6F**). These results indicate that the mutations enhance editing efficiency by shifting pathway partitioning toward the productive pathway.

## Discussion

Here, we integrated cryo-EM with biochemical assays to reveal the productive GC→AT recombination pathway and the nonproductive AT→GC pathways, along with the structures of key intermediates (Figs. 1C and 5D). We show that Cre-*loxP* recombination is inherently incomplete because Cre-*loxP* complexes can partition between two competing conformational states. The productive GC→AT state efficiently proceeds through recombination and converts into the nonproductive AT→GC product state, whereas the AT→GC state barely converts back into the productive GC→AT state. This kinetic asymmetry arises from a biased conformational ratchet: Cre and *loxP* preferentially assemble into the productive conformation, which efficiently undergoes first-strand exchange on the GC-strands and second-strand exchange on the AT-strands, whereas the nonproductive conformation has to experience first-strand exchange on the AT-strands and second-strand exchange on the GC-strands to complete recombination which rarely occurs. Guided by this mechanism, we combined high-throughput phenotyping with directed evolution to engineer Cre variants that shift pathway partitioning toward productive recombination and greatly improve editing efficiency.

Previous studies showed that recombined Cre-*loxP* products are stable and resistant to dissociation and reversal (*25–28)*. Our results provide a structural explanation for this kinetic irreversibility. In the forward pathway, NTDs preferentially synapse to form a GC→AT Open-X conformation, enabling first-strand exchange on the GC strands. Holliday-junction formation then promotes NTD detachment and desynapsis, allowing the HJ to isomerize into Iso-X for second-strand exchange on the AT strands. After the second strand exchange, the complex adopts a AT→GC H-shape conformation maintained mainly by CTD synapsis. This NTD-desynapsed product state acts as a structural checkpoint. It blocks efficient return to Iso-X and less efficiently converts into the low productive AT→GC Open-X state. Even if AT→GC Open-X forms, it poorly supports first-strand exchange and the subsequent second strand exchange (Figs. 1D, 4C,D and 5C,D). As a result, the recombined product remains trapped in a long-lived Cre-bound complex, providing a kinetic basis for incomplete recombination on short timescales (*25–27*).

Our findings may also explain why Cre-*loxP* recombination rarely reaches completion. If four Cre molecules and two *loxP* sites initially assemble into an AT→GC H-shape substrate complex, the complex is likely trapped in this unrecombined state or the subsequent low-productive AT→GC Open-X or GC→AT Iso-X intermediates. These unrecombined complexes most likely correspond to the previously reported nonproductive “wayward” complexes observed in single-molecule TPM and smFRET studies (*26–28*, *73*, *74*). Such trapped states could account for the long-standing observation that Cre-mediated inversion, insertion, and excision rarely approach 100% efficiency *in vitro* or *in vivo* (*24*, *26*, *49*, *50*). Consistent with this model, smFRET studies estimated the lifetime of these trapped complexes to exceed one hour (*26*), far longer than the optimal cell-cycle time of *E. coli* (*75*), the host of phage P1 (*76*), from which the Cre-*loxP* system originate.

Spacer asymmetry appears to be central to this pathway bias (**Fig. 5)**. Previous studies suggested that asymmetric bending of *loxP* duplexes determines the preferred order of strand exchange. We found that GC→AT Open-X exhibits greater DNA bending and twisting than AT→GC Open-X (Fig. 5A,B). This geometry brings the GC-strand cleavage sites close to the catalytic residue Y324 through αM-N/β2-3 loop interactions within intra-*loxP* protomers (*2*, *29–31*, *37*, *51*, *55*), enabling efficient cleavage (Fig. 5C and fig. S13F-H). These interactions are absent in AT→GC Open-X, leaving Y324 too far from the AT-strand cleavage sites for efficient catalysis (**Fig. 5C)**. After GC-strand exchange, spacer asymmetry may further bias HJ isomerization toward the AT→GC Iso-X state, allowing second-strand exchange and product formation (**fig. S15**). This is consistent with previous findings that first-strand exchange occurs preferentially on the GC strands (*30*, *32–35*, *37–39*, *59*), whereas second-strand exchange occurs preferentially on the AT strands (*32–35*, *69*, *70*). Here, we found that the combined strand-exchange preferences for the first and second exchanges make the productive pathway 96-fold more efficient than the nonproductive pathway (**Fig. 4C and D**). Whether spacer asymmetry alone directs HJ dynamics, or whether synapsed CTDs also contribute to this bias (*31*), remains an important question for future study.

The Cre-*loxP* system has been widely used in genome engineering for decades because of its simplicity and robustness (*24*, *45*, *47*, *77–82*). Previous efforts to improve editing efficiency have largely focused on engineering *loxP* sites to suppress reversal (*19*, *20, 24*, *79*, *83*, *84*). Our findings suggest a complementary strategy: tuning the partitioning equilibrium between productive and nonproductive pathways. Using high-throughput phenotyping and directed evolution, we identified Cre variants that favor productive Cre-*loxP* assembly and reduce formation of less productive complexes (**Fig. 6)**. These variants achieved >1.8-fold higher recombination efficiency than wild-type Cre. Further engineering of Cre, *loxP*, or both may shift pathway partitioning even more strongly toward productive recombination and thereby further improve editing efficiency.

In sum, our findings provide a unified framework for understanding how pathway partitioning controls Cre-*loxP* recombination efficiency. This framework may also guide mechanistic of other tyrosine recombinases, which share a Cre-like architecture consisting of a core DNA-binding domain and a catalytic domain and recognize target sites containing asymmetric spacer regions (*85–88*). These shared features raise the possibility that other tyrosine recombinase–specific site complexes may likewise adopt two distinct conformations, thereby partitioning recombination into two distinct pathways. More broadly, integrating this unexpected structural knowledge, high-throughput screening, and AI-guided design could accelerate the development of more efficient and programmable recombinase systems for genome engineering and synthetic biology.

## Acknowledgments

We acknowledge the instrumentation and experimental support of the CryoEM Facility at the Center for Biomedical Research Core Facilities (Westlake University). We thank Ruyi Ma (Westlake University), Dr. Po-Yi Ho (Westlake University), Dr. Rui Fang (Westlake University), Dr. Enzhi Shen (Westlake University), Dr. Hongtao Yu (Westlake University), Yunjia Li (Institute of Genetics and Developmental Biology, Chinese Academy of Sciences), Mengquan Yang (Westlake University), Yinping Gao (Westlake University), Dr. Jing Huang (Westlake University), Siyao Li (Westlake University), Yuechan Wang (Westlake University), Dr. Huaizong Shen (Westlake University), Dr. Qi Hu (Westlake University), Dr. Thuan Beng Saw (Westlake University) and Mingxi Yao (Southern University of Science and Technology) for their helpful discussions and suggestions.

## Funding

State Key Laboratory of Gene Expression and the Westlake Center for Genome Editing under Program No. 21200000A992510/001

Start-up funding from the Foundation of Westlake University (J.X., J.Z. and Z.S.)

The National Natural Science Foundation of China grants 32270669 (J.Z.), 32571732 (J.Z.), and 32271264 (Z.S.)

The High-level Talents Special Support Program of Zhejiang Province (2023R5245 to Z.S.).

## Author Contributions

Conceptualization: X.C. and J.Z.

Methodology: X.C., S.W., Y.Z., J.Y., L.Y., R.G., F.C, J.X., C.G., Z.S. and J.Z.

Investigation: X.C., S.W., Y.Z., Z.S. and J.Z.

Writing–original draft: X.C. and J.Z.

Writing &editing, X.C., J.X., Z.S. and J.Z

Funding acquisition, J.Z., Z.S., J.X., C.G.

Supervision, J.Z., Z.S., J.X., C.G.

## Data and materials availability

All data are available in the manuscript or the supplementary information. The cryo-EM maps have been deposited in the Electron Microscopy Data Bank (EMDB) under the accession codes: EMD-67017 (AT-Synaptic OpenX Cre tetrameric complex), EMD-67021 (GC-Synaptic OpenX Cre-*loxP* tetrameric complex), EMD-67022 (Iso-X Cre-*loxP* tetrameric complex) and EMD-67023 (H-shape Cre-*loxP* tetrameric complex). The atomic coordinates have been deposited in the Worldwide Protein Data Bank (wwPDB) under the accession codes: 9XM9 (AT-Synaptic OpenX Cre-*loxP* tetrameric complex) and 9XMD (GC-Synaptic OpenX Cre-*loxP* tetrameric complex). All materials generated in this study are available from the corresponding author upon request: Jia Zheng.

## Supplementary Materials

### Materials and Methods

#### Strains and plasmids

We used the *Escherichia coli* strain BW27783 (CGSC 12119) as a host for cloning and expressing Cre and its mutants, which were inserted downstream of an arabinose-inducible promoter between the restriction sites *Xho*I and *Hind*III in the kanamycin-resistant plasmid pBAD202/D-TOPO (K4202-01, Invitrogen). The arabinose-inducible promoter ensures homogeneous expression of Cre and its mutants in BW27783 following arabinose induction. The DH5α strain was used for isolating plasmids with high yield and purity whenever required.

#### Plasmid construction

We obtained the full-length DNA sequence of Cre from the genome of Bacteriophage P1 (*76*) and ordered its synthesized DNA from GenScript (Nanjing, China). We inserted the full-length Cre gene into the pBAD202/D-TOPO vector between the restriction sites *Xho*I and *Hind*III using restriction enzyme digestion and ligation. After chemical transformation, we confirmed the correct construction by Sanger sequencing of 2-4 colonies. We designated the correctly constructed plasmid as pBAD202-Cre.

To add a His-tag to the C-terminus of Cre, we designed a pair of primers His-F and His-R (**Table S3**) and performed whole-plasmid PCR using pBAD202-Cre as the template. We purified the PCR product using the Cycle Pure Kit (D6492, Omega), followed by digestion with 1 μL of *Dpn*I (FD1704, Thermo Fisher) in a total reaction volume of 50 μL at 37 °C for 1 hour. We purified the *Dpn*I-digested product again using the Cycle Pure Kit, after which we mixed 5 μL of the purified product with 5 μL of 2× Seamless Cloning Mix (D7010M, Beyotime). Subsequently, we used 5 μL of the resulting DNA mixture for chemical transformation and verified the construction by Sanger sequencing 2-4 colonies. We designated the verified plasmid as pBAD202-Cre-His.

To construct the mutant A36V/T41F or K201A, we designed primer pairs (A36V-F/A36V-R, T41F-F/T41F-R and K201A-F/K201A-R) carrying the respective mutations (**Table S3**) and performed whole-plasmid PCR using pBAD202-Cre-His as the template. We treated the PCR products using the same protocol as described above, including *Dpn*I digestion, purification, and seamless cloning. After chemical transformation, we confirmed the correct constructs by Sanger sequencing of 2-4 colonies.

#### Preparation of chemical competent cells and chemical transformation

To prepare chemical competent cells, we inoculated a single colony of *E.coli* BW27783 or DH5α into 10 mL of LB and incubated at 37 °C with shaking at 220 rpm for ∼14 h; the next day, we transferred 0.5 mL overnight culture into 50 mL of fresh, pre-warmed LB and incubated at 37 °C with shaking at 220 rpm until the optical density at 600 nm (OD₆₀₀) reached ∼ 0.6. The culture was then immediately chilled on ice for 30 min, transferred to pre-chilled centrifuge tubes, and centrifuged at 4 °C for 10 min at 2,000 g. We carefully aspirated the supernatant and gently resuspended the cell pellet in 10 mL of ice-cold 0.1 M CaCl₂ solution. We centrifuged the cell suspension again at 2000 g and 4 °C for 10 min, followed by aspirating the supernatant completely. We then used 2 mL of ice-cold 0.1 M CaCl₂ supplemented with 20% (m/v) glycerol to re-suspend cell pellet. The cell suspension was aliquoted into 50 μL portions in pre-chilled microcentrifuge tubes, rapidly frozen in a dry ice/ethanol bath, and stored at −80 °C.

To perform chemical transformation, we added 5 μL of plasmid to 50 μL of chemically competent cells and incubated the mixture on ice for 30 min. Subsequently, we incubated the mixture at 42 °C for 90 s, followed by 3–5 min on ice. Next, we added 600 μL of SOB broth (20 g tryptone, 5 g yeast extract, 0.5 g NaCl, 0.186 g KCl, 0.95 g MgCl₂, 0.37 g MgSO₄, 20 mM glucose) and incubated the culture at 37 °C with shaking at 220 rpm for one hour. Finally, we sampled 100 μL of the recovery culture and plated it on LB agar containing 50 ng/μL kanamycin for overnight incubation. The following day, we selected 2-4 colonies for Sanger sequencing. We regrew the correctly constructed strains in liquid LB broth at 37 °C with shaking at 220 rpm overnight and prepared glycerol stocks (25% final concentration, v/v) for storage at −80 °C for subsequent experiments.

#### Protein expression and purification

We streaked glycerol stocks of the wild-type Cre or its mutants onto LB agar plates containing 50 ng/μL kanamycin and incubated them overnight at 37 °C. We inoculated a single colony from the plate into 10 mL LB supplemented with 50 ng/μL kanamycin and incubated the culture overnight at 37 °C with shaking at 220 rpm. We transferred 4 mL of the overnight culture into 400 mL LB containing 50 ng/μL kanamycin in a 2 L baffled flask and continued incubation until the OD_600_ reached ∼ 0.6. We then added L-arabinose to a final concentration of 0.02% to initiate induction. After ∼12 hours of induction at 37 °C with shaking at 180 rpm, we pelleted the cells by centrifugation at 4,000 g and 4 °C for 20 min.

We thawed the cell pellets on ice and resuspended them in 100 mL lysis buffer (50 mM NaH_2_PO_4_, pH 8.0; 300 mM NaCl; 10 mM imidazole; 1 mM PMSF (P7626, Sigma-Aldrich); 1× Protease Inhibitor Cocktail (P1030, Beyotime). We lysed the cells using a JNBio JN-Mini homogenizer at 800 bar and 4 °C for 1 min, repeating the process three times to ensure complete cell disruption. We centrifuged the lysate at 4,000 g and 4 °C for 30 min and filtered the supernatant through a 0.45 μm PES membrane (SLHPR33RS, Millipore). Next, we used a gravity column packed with 5 mL Ni–NTA affinity resin (L00250, GenScript) to purify the His-tagged wild-type Cre or its mutants from the supernatant. We first equilibrated the resin with 50 mL of equilibration buffer (50 mM NaH_2_PO_4_ pH 8.0, 300 mM NaCl, 10 mM imidazole). We loaded the filtered supernatant onto the resin and performed two sequential washes using 50 mL of 20 mM and 60 mM imidazole buffers, respectively. We eluted the His-tagged protein into separate tubes using ∼ 20 mL of 250 mM imidazole. We assessed the purity of the protein in each fraction by SDS–PAGE (M00928, GenScript) and combined the fractions containing high-purity protein. We concentrated the pooled protein using an Amicon Ultra centrifugal filter (10 kDa MWCO, UFC901024, Millipore) and exchanged the buffer to storage buffer (25 mM HEPES, pH 8.0; 100 mM NaCl; 5 mM MgCl_2_). This process typically yielded 5–10 mg/L of wild-type Cre or its mutants, as quantified by absorbance at 280 nm. When necessary, we performed further purification using the ÄKTA pure™ protein purification system (MS-LC001, Cytiva) equipped with a Superdex 200 Increase 10/300 GL column (28990944, Cytiva). Specifically, we filtered the sample through a 0.22 μm membrane (SLGPR33RB, Merck) and loaded the filtered sample onto the column in HEPES buffer (25 mM HEPES,100 mM NaCl, 5 mM MgCl_2_, pH 7.5). We maintained a flow rate of 0.5 mL/min, with fractions collected according to UV absorbance at 280 nm. We analyzed the purity and homogeneity of the target protein in each fraction by SDS-PAGE. We pooled the fractions with high purity and homogeneity and concentrated using an Amicon Ultra centrifugal filter as described above. Purified proteins were used in subsequent experiments.

#### Preparation of the loxP and synthetic HJ substrates

To prepare the normal *loxP* substrate (**Fig. 1A)** and the substrate *loxP* 0–20 (**Fig. 3C)**, we ordered two pairs of HPLC-purified complementary DNA oligos **(Table S3**) from GenScript (Nanjing, China) and resuspended them in nuclease-free water at a concentration of 100 μM. We combined equimolar amounts of each paired oligonucleotide in 1× Annealing Buffer (10 mM Tris-HCl, 100 mM NaCl, pH 8.0) to achieve a final concentration of 5–10 μM. We heated the mixtures at 95 °C for 5 min and gradually cooled it down to 25°C at a rate of 0.1°C every 8 s using an Eppendorf Mastercycler. We assessed duplex formation by 5% native PAGE in 1× TBE, with gels stained using GelBlue (SB-S2019, Share-bio). Successful annealing was confirmed by a single sharp band at the expected electrophoretic mobility and minimal presence of single-stranded species. We stored the successfully annealed *loxP* or *loxP* 0–20 at −20 °C and avoided repeated freeze–thaw cycles prior to use. We followed the same procedure to prepare fluorescently labeled substrates (Cy5/Cy5.5) (**Table S3**).

To prepare the synthetic HJ substrates, including WT-HJ, HJ-ND, and HJ-ND-Q, we ordered four complementary oligonucleotides for each substrate (HJ-1 to HJ-4, HJ-ND-1 to HJ-ND-4, and HJ-ND-Q-1 to HJ-ND-Q-4; **Table S4**) and assembled them at equimolar ratios following the same annealing procedure described above, with the addition of 5 mM MgCl₂ to stabilize the junction core (*33*). We verified the formation of the HJ structure by 5% native PAGE in 1× TBE buffer, where properly folded junctions migrated as discrete, higher-order bands. To obtain high-purity HJ substrates, we used a PAGE Gel Extraction Kit (D0106, Beyotime) to gel-purify the sample by excising the HJ band. We stored the purified HJ substrates at −80 °C for the subsequent experiment.

#### Preparation of protein–DNA complexes

We mixed 24 μM wild-type Cre (or Cre mutants) with 4 μM DNA substrate in Cryo-EM buffer (25 mM HEPES, 100 mM NaCl, 5 mM MgCl₂, pH 7.5). We incubated the mixture at 37 °C for 1 hour and concentrated it using 100 kDa MWCO filters (UFC910024, Amicon Ultra, Millipore). We used the ÄKTA pure™ system (Cytiva) to isolate protein–DNA complexes following the procedure described under “Protein Expression and Purification”. We pooled fractions corresponding to protein–DNA complexes, concentrated them to a DNA concentration of 1-2 μM, and used them directly for cryo-EM grid preparation.

#### Cryo-EM grid preparation and data collection

We glow-discharged Quantifoil R1.2/1.3 300-mesh gold grids (Quantifoil, Jena, Germany) at 15 mA for 45 s using a PELCO easiGlow™ Glow Discharge System (91000, Ted Pella). We added 3 μL of sample to each grid, blotted for 3.5 s with a blot force of 5 under 100% humidity at 4 °C, and plunge-froze the grids in liquid ethane using a Vitrobot Mark IV (A63810, Thermo Fisher).

To determine the preliminary structures of Cre-*loxP* complexes based on 2D classification, we collected cryo-EM data on a Glacios 2 transmission electron microscope (Thermo Fisher Scientific) operating at 200 kV, equipped with a Falcon 4i Direct Electron Detector. We recorded movies at 120,00 or 150,000× magnification, corresponding to a physical pixel size of 1.2 Å and an accumulated dose of 50 e–/Å^2^. To perform 3D structure determination, we collected cryo-EM data on a Titan Krios G4 Cryo-TEM (Thermo Fisher Scientific) operating at 300 kV equipped with a Falcon 4i Direct Electron Detector and Selectris X Imaging Filter at a nominal magnification of 130,000× (corresponding to 0.92 Å/pixel) and an accumulated dose of 50 e–/Å^2^.

#### Image processing and 3D reconstruction

A total of 9,960 untilted and 13568 tilted Movie Sstacks were collected for the Cre-DNA complex sample on Titan Krios G4 Cryo-TEM. Patch motion correction, patch CTF estimation and the following processing steps were performed in CryoSPARC (*89*). Micrographs with better than 10 Å resolution and relative ice thickness ranging from 1 to 1.1 were selected for particle picking. Generally, particles were initially picked up with Topaz using a pretrained model (*90*). Class averages representing projections in different orientations selected from the second round of 2D classification were used as templates for Topaz model training. Then the generated model was used to pick particles for whole datasets. Particles were sorted by 2D classification and particles with clear structural features were chosen for generating initial maps. After several cycles of *ab-initio* reconstruction and heterogeneous refinement, particles from the five classes of heterogeneous refinement were applied to non-uniform refinement. DeepEMhancer was used to sharpen maps and improve map quality (*91*).

Our final maps reached 2.7–3.7 Å global resolution (FSC 0.143). We calculated FSC curves and orientation distributions, applied map sharpening, and confirmed the absence of overfitting using gold-standard FSC. To analyze the conformational heterogeneity of iso-X and H conformations, we performed 3D variability analysis in cryoSPARC v4.6 using three modes and 20 components, with consensus maps low-pass filtered to 5 Å.

#### Model building and refinement

We fitted the atomic structures of Cre–DNA complexes (PDB IDs: 1NZB, 7RHX, 7RHU, 3CRX, 2CRX) into cryo-EM density maps by rigid-body docking. The initial models were iteratively manually built in Coot (*92*) and refined with real-space refinement in Phenix (*93*, *94*). Model validation was performed in Molprobity (*95–97*). Representative cryo-EM images, 2D class averages and 3D maps of each complex are shown in **fig. S2**. Data collection and processing, model refinement and statistics are shown in **Table S1**. Structural images were generated in UCSF Chimera (*98*), ChimeraX (*99*) and PyMOL (Schrödinger, LLC.).

#### Electrophoretic mobility shift Assay (EMSA)

We incubated 0.5 nM Cy5.5-labeled *loxP* DNA (**Table S3**) with 0–256 nM protein or 4 μM unlabeled *loxP* DNA (**Table S3**) with 24 μM protein in reaction buffer (33 mM Tris-HCl, pH 7.5; 50 mM NaCl; 10 mM MgCl₂) at 37 °C for 30 min. We loaded 5 μL of each reaction mixture onto a 5% native PAGE gel (LC5805, Sangon) and ran the electrophoresis in 1× TBE at 120 V on ice for 40 min. We stained the unlabeled Cre-DNA samples by using GelBlue. We imaged gels using the Odyssey CLx Imaging System (9140, LI-COR Biosciences).

#### SDS–PAGE analysis

We denatured protein samples by heating at 95 °C for 10 min. We loaded 5 μL of each sample onto an SDS–PAGE gel (M00657, Gelscrpit) and performed electrophoresis in 1× Tris-Glycine-SDS buffer (D1610, Beyotime) at 120 V for 45 minutes on ice. We stained the gels with Coomassie Brilliant Blue R-250 (ST1119, Beyotime).

#### Quantification of the frequencies of GC→AT and AT→GC H-shape or Iso-X Complexes

We quantified the frequencies of GC→AT and AT→GC H-shape complexes by analyzing grayscale intensities of DNA arms in 2D class averages. We identified the two DNA arms adjacent to helices αJ and αM as AT arms (from AT→GC complexes) and the distal arms as GC arms (from GC→AT complexes). We measured the grayscale intensities of GC and AT arms using ImageJ (*100*) and calculated the relative frequency of each conformation by dividing the density of GC or AT arms by the total density of all four arms (**fig. S9**). To correct background noise, we placed a rectangular area adjacent to each particle, matching the area of a DNA arm, and used it for subtracting the background signal. For each 2D class, we then calculated the relative grayscale intensities of the two GC arms and the two AT arms. The sample-level frequencies of the GC→AT and AT→GC conformations were subsequently calculated as particle-number-weighted averages of the corresponding values across all 2D classes.

#### Determination of structural similarity and DNA bending degree of Cre–DNA complexes in 2D class average

We first used the python package *skimage metrics* (*101*) to perform the sub-pixel registration for the raw 2D micrographs of Cre–DNA complexes before estimating their structure similarities and DNA bending degrees. Specifically, we denoised the images with a Gaussian filter (σ ≈ 1.0 px) to suppress high frequency noise and then normalized their intensities to the range [0,1] with an outlier clipping of 0.5% to generate foreground masks. All subsequent analyses were restricted to the masked regions to minimize bias from background signals.

To assess overall structural similarity, we conducted pairwise comparisons of complexes following sub-pixel registration. We corrected global translation using phase correlation, estimated in-plane rotation in log–polar space, and refined alignment by maximizing local similarity. Structural similarity was quantified using the Structural Similarity Index (SSIM) with an 11 × 11 Gaussian-weighted sliding window (σ ≈ 1.5), where SSIM values range from 0 to 1, with higher values indicating greater similarity. To evaluate SSIM validity, we computed the Mean Squared Error (MSE) based on pixelwise differences within the intersection of the foreground masks.

To measure the DNA bending degree of Cre-*loxP* complex in 2D classification averages, we first used the Python package *skimage.morphology.skeletonize* (*101*) to identify the four DNA arms by adaptive thresholding and extract their skeletons. Specifically, we defined the centroid of the protein-DNA complex as the intensity-weighted center of the dense core region and located the distal endpoint of each DNA arm as the skeleton terminus farthest from this centroid. We then calculated the acute angle between the two closest DNA arms, which we used as a measure of the DNA bending degree in the Cre-*loxP* complex.

To determine protomer structural similarity, we first divided each complex into four quadrants using principal component axes centered on the protein centroid. We then identified a quarter-sector region containing a protomer as the region of interest (ROI). We aligned a protomer from one complex with a protomer from another complex by rotating the latter to maximize the structural similarity index (SSIM) within the ROI; the resulting SSIM value represented the protomer structural similarity between the two complexes. We computed the mean squared error (MSE) to validate the SSIM results.

#### Determination of the DNA bending and protein rotation degree in the Cre–loxP 3D model

To measure the DNA bending and rotation degree in the Cre–*loxP* 3D model, we first calculated the geometric centers of the two 13-bp Cre-binding half sites using PyMOL and defined their inerted axes by principal component analysis of the atomic coordinates. The bending and rotation angles between the two axes were then computed as the inter-vector angles projected onto the plane defined by the DNA helical axes.

To quantify the rotation angle of CTD, we calculated the geometric center of each CTD monomer in PyMOL and defined its orientation vector from the center of mass of the catalytic core to the CTD center. The CTD rotation degree was obtained by measuring the dihedral angle formed by the vectors of two corresponding CTDs across the synaptic interface on the same *loxP* site, representing their relative twisting motion during recombination.

#### Octyl-β-D-glucoside detergent perturbation assays

To test whether detergent perturbs NTD binding, we added octyl-β-D-glucoside (OG; O8001, Sigma-Aldrich) at final concentrations of 0.05–1.0% (w/v) to assembled protein–DNA complexes immediately before grid freezing. We prepared control samples in parallel under identical conditions but without the addition of OG.

#### Cryo-electron tomography sample preparation, data collection, and tomogram reconstruction

We incubated the *loxP* 0-20 DNA substrate (50 ng μL⁻¹) with purified Cre at a Cre:*loxP* molar ratio of 6:1 for 1 h at 37 °C. Where indicated, we added octyl glucoside (OG) to a final concentration of 0.5% (v/v). Prior to grid preparation, we mixed 10 nm colloidal gold fiducials (Cytodiagnostics) with the sample at a sample-to-gold volume ratio of 5:1. We glow-discharged Quantifoil R1.2/1.3 300-mesh gold grids (Quantifoil, Jena, Germany) at 15 mA for 45 s using a PELCO easiGlow Glow Discharge System (Ted Pella). We applied 3 μL of sample to each grid, blotted for 3.5 s with a blot force of 5 at 4 °C and 100% humidity, and plunge-froze the grids in liquid ethane using a Vitrobot Mark IV (Thermo Fisher Scientific).

For cryo-tilt series data acquisition, we performed on a Titan Krios G4 cryo-transmission electron microscope (Thermo Fisher Scientific) operated at 300 kV and equipped with a Falcon 4i direct electron detector and a Selectris X imaging filter. We used Tomo5 (Thermo Fisher Scientific) to acquire tilt-series at a nominal magnification of 81,000× (pixel size of 1.58 Å/pixel) over an angular range of −60° to +60° in a dose symmetric scheme with 3° increments, with a total accumulative electron dose of 150 e⁻/Å² per tilt series.

Tilt-series were processed using the IMOD package (*102*). The raw movies from each tilt angle were performed beam-induced motion correction and assembled to generate tilt-series using alignframes. We then performed tilt-series alignments with colloidal gold particles as fiducial markers, and reconstructed tomograms at a binning factor of 6. The contrasts of tomograms were further improved by denoising using Icecream (*103*) or CryoCARE (*104*). To illustrate the positions of particles, we visualized representative XY slices and the corresponding orthogonal XZ slices from the reconstructed tomograms in 3dmod. The upper and lower boundaries of air-water interfaces were manually identified.

#### Quantification of recombination efficiency by qPCR

The substrate DNA contains two inverted *loxP* sites flanking an 806-bp cassette encoding Cre (**fig. S7**). We mixed 4 nM DNA with varying concentrations of Cre protein and incubated at 37 °C for 1 h. To stop the reaction, we heated the samples at 75 °C for 10 min and then diluted them 100-fold using ddH_2_O. We used the diluted solutions as templates for qPCR. We designed a 5’-FAM/3’-MGB labeled probe to detect unrecombined DNA and a 5’-VIC/3’-MGB probe to detect recombined DNA (**Table S4**). We generated standard curves using defined mixtures of recombined and unrecombined templates (**fig. S7**). We ran the qPCR assays on Biorad CFX connect Real-Time PCR Detection System with AceQ qPCR Probe 2x Master Mix (Q112-02, Vazyme), using the following thermal cycling protocol: initial denaturation at 95 °C for 10 minutes, followed by 40 cycles of 95 °C for 15 seconds and 60 °C for 1 minute. We analyzed the data using Biorad CFX Masestro Software and reported the results as percentage recombination. Each data point was measured in at least technical triplicate.

To quantify the preference for first-strand exchange, we prepared two *loxP* substrates, *loxP* S1 and *loxP* S2, by annealing synthetic single-stranded oligonucleotides (**Table S3**). The *loxP* site in *loxP* S1 was flanked by arm 1 (blue) and arm 2 (red) and contained a unique 5’ overhang on the GC-strand. In *loxP* S2, the *loxP* site was flanked by arm 3 (purple) and arm 4 (yellow) with a unique 5’ overhang on the AT-strand (**fig. S13A**). We mixed *loxP* S1 and *loxP* S2 at a 1:1 molar ratio (total DNA, 4 μM) with wild-type Cre (16 μM) and incubated at 22°C for 1 h. Reactions were terminated by addition of Proteinase K (final concentration, 2 mg/mL) and SDS (0.1%), followed by incubation at 50°C for 20 min to degrade Cre. Products were resolved by native PAGE as described in “Preparation of *loxP* and synthetic HJ substrates” (**fig. S13B**). We excised the HJ intermediate band and the recombination product P1 separately (**fig. S13B**), then purified and concentrated the resulting DNA by electroelution using a D-Tube Dialyzer (MWCO 3.5 kDa; Merck 71508-M). We diluted the purified HJ DNA to approximately 0.01–0.05 ng/μL for subsequent qPCR analysis. We designed primer pair P1/P2 to selectively amplify the GC-strand exchange product and primer pair P3/P4 to specifically amplify the AT-strand exchange product (middle left and middle right in **fig. S13A**, respectively; **Table S4**). The detection probes—FAM and VIC—each contained a 4-nucleotide sequence complementary to the GC-strand or AT-strand, respectively. Both probes carried a minor groove binder (MGB) at the 3’ end and a fluorophore at the 5’ end (FAM for the GC-strand probe, VIC for the AT-strand probe). We performed qPCR by mixing the purified HJ DNA with either P1/P2 and the FAM probe to quantify the exchanged GC strand or with P3/P4 and the VIC probe to quantify the exchanged AT strand. To generate standard curves, we serially diluted the purified recombination product P1 and performed qPCR using the primer/probe sets P1/P2/FAM and P3/P4/VIC, respectively (**Table S4**). We followed the same procedure as described in the last paragraph to perform qPCR and data analysis.

To quantify the preference for the second-strand exchange, we incubated the purified HJ with 5 nM Cre at 37 °C for 1 h followed by heat inactivation at 75 °C for 10 min. We then gradient diluted the sample and perform qPCR using the primer/probe sets P1/P2/FAM and P3/P4/VIC, respectively. We followed the same procedure as described above to perform qPCR and data analysis.

#### Molecular dynamics simulations

We began with the cryo-EM structure of the AT-strand cleaved Iso-X conformation, which lacked density for residues 199–208 in chains B and D. We used MODELLER (*105*) to rebuild these missing loops with the cryo-EM structure as a template and selected the resulting model with the best DOPE score. To eliminate steric clashes, we minimized the structure in PyRosetta (*106*) with the full-atom energy function and a MinMover algorithm (tolerance = 0.01; max iterations = 1000), allowing side-chain flexibility while keeping the backbone and inter-chain contacts fixed to maintain the overall architecture. We performed 20 rounds of minimization and observed rapid convergence during the first iteration. We used the resulting minimized model for subsequent molecular dynamics simulations.

We performed all-atom molecular dynamics simulations of HJ Iso-X and AT-strand cleaved Iso-X using GROMACS 2021 (*107*) on NVIDIA V100 GPUs, with the CHARMM36m force field for both protein and DNA and the TIP3P water model. We immersed the energy-minimized structure in a dodecahedral box with a 1.0 nm buffer, solvated it explicitly with water, and neutralized the system using 0.15 M NaCl. We first minimized the system via steepest descent for 50,000 steps with a maximum force tolerance of 1000 kJ/mol/nm. Subsequently, we conducted two equilibration phases: (i) a 100 ps NVT equilibration at 300 K with position restraints on heavy atoms and velocities initialized from a Maxwell distribution, followed by (ii) a 100 ps NPT equilibration at 300 K and 1 bar using isotropic pressure coupling. Throughout both stages, we applied the LINCS algorithm to constrain bonds, used a 2-fs time step, and separately coupled the temperature of the protein, DNA, and solvent using a V-rescale thermostat.

We conducted three independent 100-ns production simulations under NPT conditions at 300 K and 1 bar with restraints removed. We applied PME to handle long-range electrostatics and truncated van der Waals interactions at 1.0 nm, incorporating standard dispersion corrections. Trajectories were saved every 10 ps for analysis. The simulations yielded stable ensembles of the Iso-X tetrameric complex, enabling downstream structural and energetic characterization.

### Construction of mutation library and directed evolution

We introduced random mutations into the Cre coding region by error-prone PCR. Each 50 µL reaction contained 35.25 µL ddH₂O, 2.5 µL template plasmid (1 ng/µL), 5 µL 10× ThermoPol buffer (M0267L, NEB), 0.25 µL Taq DNA polymerase (5 U/µL, M0267L, NEB), 2 µL dNTPs (10 mM; R0192, Thermo Scientific), 1.5 µL 8-oxo-GTP/dPTP (100 µM; TriLink Biotechnologies), and 1 µL each of MutaCreF and MutaCreR. To assign each variant at least one unique 20-bp DNA barcode, we designed MutaCreR with 20 randomized nucleotides (**Table S2**). We amplified the library using the following program: 95 °C for 30 s; 22 cycles of 95 °C for 20 s, 65 °C for 30 s, and 68 °C for 3 min. After amplification, we purified the PCR products with a Cycle Pure PCR purification kit (OMEGA), added 1 µL FastDigest DpnI (FD1704, Thermo Fisher), 1 µL FastDigest NcoI (FD0574, Thermo Fisher), 1 µL FastDigest BbsI (FD1014, Thermo Fisher) and incubated the reaction at 37 °C for 12 h. After overnight digestion, we purified the mutated Cre pool with the same purification kit and used it as the insert for ligation.

Before each selection round, we cloned the Cre-barcode library into a fresh unflipped reporter plasmid backbone. The reporter plasmid contained a crystal violet-inducible Cre expression cassette, a barcode region, oppositely oriented *loxP* sites, and an mDHFR reporter cassette (Fig. 6A)**. In the** unflipped configuration, mDHFR faced away from the constitutive promoter and therefore did not express. Cre-mediated recombination inverted the *loxP*-flanked region and placed mDHFR in the expressed orientation, thereby coupling Cre activity to mDHFR expression and TMP resistance.

We performed directed evolution for three generations. In each generation, we transformed the mutation library into fresh competent cells. After transformation and recovery, we transferred 1% of the library culture into 3 mL fresh medium containing 2 µM crystal violet (CV) and one of nine TMP concentrations, spanning 8-2,048 ng/µL, with four independent biological replicates per TMP condition. We grew the cultures at 37 °C with shaking at 220 rpm for 18h. Thus, each generation covered a selection matrix of nine TMP concentrations and four biological replicates.

After selection, we extracted plasmids from each culture and used the pools as templates for Nanopore sequencing, NGS-based phenotyping, and the next round of mutagenic PCR. After each selection round, we amplified or excised the Cre-barcode fragment using paired primers (**Table S5**) and reintroduced it into a fresh unflipped reporter backbone by restriction digestion and ligation. This recloning step reset the reporter before the next generation and ensured that each round measured newly generated recombination events rather than carried-over flipped plasmids.

#### Nanopore sequencing

To link Cre genotypes to their associated barcodes, plasmid DNA was extracted separately from each generation of the library. The plasmids were digested with HindIII and NcoI to excise the Cre–barcode fragments, which were subsequently purified by gel extraction. The purified fragments were subjected to Nanopore sequencing by Wuhan Benagen Technology Co., Ltd. They prepared the library using the SQK-LSK114 Ligation Sequencing Kit (Oxford Nanopore Technologies) and sequenced it on a PromethION platform with a R10.4.1 flow cell, yielding approximately 60 Gb of raw data. We used long reads spanning both the Cre coding sequence and the barcode to assign each barcode to its corresponding Cre amino acid mutation.

#### PE150 sequencing

We amplified the barcode region from plasmid pools by PCR. For each sample, corresponding to a specific TMP selection concentration and replicate population, we added a unique pair of 20-nt sample barcodes using primers listed in **Table S5**. Each 40 µL PCR reaction contained MegaFi Fidelity 2× PCR MasterMix (ABM Inc., G887), 0.25 µM of each primer, and 10 ng plasmid template. We used the following thermal cycling program: 95 °C for 30 s; 16 cycles of 95 °C for 20 s, 56 °C for 30 s, and 72 °C for 30 s; and a final extension at 72 °C for 2 min.

We analyzed 2 µL of each amplicon by agarose gel electrophoresis and quantified band intensities with ImageJ (*100*). We then pooled equal amounts of amplicons from different TMP concentrations within each replicate condition. We gel-purified the pooled products with the Omega Gel Extraction Kit and submitted them to GenePlus Technology Inc. (China) for paired-end 150 bp sequencing on a BGI DNBSEQ platform. In total, we obtained approximately 10 Gb of sequencing data.

#### Barcode association of Cre library variants

We combined Nanopore sequencing and PE150 data to associate each Cre genotype with its corresponding barcode. For PE150 data from each generation, we merged paired-end reads with FLASH 1.2.11 using default parameters (*108*). We then extracted the barcode region from each merged read using the amplicon function in SeqKit (*109*). Next, we grouped merged reads by their sample-specific 20-nt barcodes, which identified replicate populations across TMP concentrations and generations (**Table S5**). From each group, we extracted the 20-nt genotype-specific barcodes and counted their occurrences in each sample. We retained only genotype-specific barcodes supported by at least 10 reads per sample.

For Nanopore sequencing data, we extracted the barcode sequence from each read and grouped reads that shared the same barcode. We discarded barcodes represented by fewer than ten reads and treated each remaining barcode group as one genotype. We mapped reads in each group to the reference Cre sequence using minimap2 and processed the resulting BAM files with the SNP-calling pipeline in Bcftools v1.12. We called a single-nucleotide variant (SNV) only when its variant allele frequency exceeded 70%. We considered a barcode-genotype pair valid only when the same barcode appeared in both the PE150 and Nanopore datasets.

Because synonymous mutations likely have minimal fitness effects and nonsense mutations usually inactivate Cre, we focused downstream analyses on missense mutations. Across all samples, this filtering yielded approximately 126,528 amino-acid-changing variants.

#### Quantifying flip ratios

We calculated the flip ratio of each genotype from its paired barcode reads. For each genotype-specific barcode, reads (Read 1 in **Fig. 6A)** containing CTGTT downstream of the barcode represented the flipped orientation, whereas reads (Read 2 in **Fig. 6A)** containing AACCG represented the unflipped orientation. We calculated the absolute flip ratio for each barcoded genotype as (Fig. 6A):

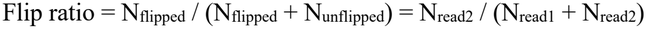

To compare samples across TMP concentrations, replicate populations, and generations, we normalized each genotype to wild-type Cre from the same sample. Specifically, we divided the absolute flip ratio of each genotype by the absolute flip ratio of wild-type Cre measured under the same condition. If a genotype carried multiple barcodes in a sample, we took the median of the normalized flip ratios across barcodes. We then took the median of the relative flip ratios across biological replicates, TMP concentrations, and generations as specified for each analysis.

To identify mutants with reproducibly higher relative flip ratios than wild-type Cre, we restricted the analysis to genotypes with at least three independent measurements (N ≥ 3 unique barcodes). We then performed one-sided t-tests with Benjamini-Hochberg FDR correction to determine whether each genotype showed a significantly higher flip ratio than wild type (P < 0.05).

We used the same procedure to test whether each genotype’s absolute flip ratio was significantly higher than that of wild-type Cre in the same sample.

#### Quantification and statistical analysis

The experiments were replicated at least three times, and all attempts at replication were successful. All comparisons, replications and sample sizes are included in the figure legends. Error bars indicate standard deviations. All statistical analyses were performed using GraphPad Prism 10.

## Supplementary Figures

**fig. S1.**
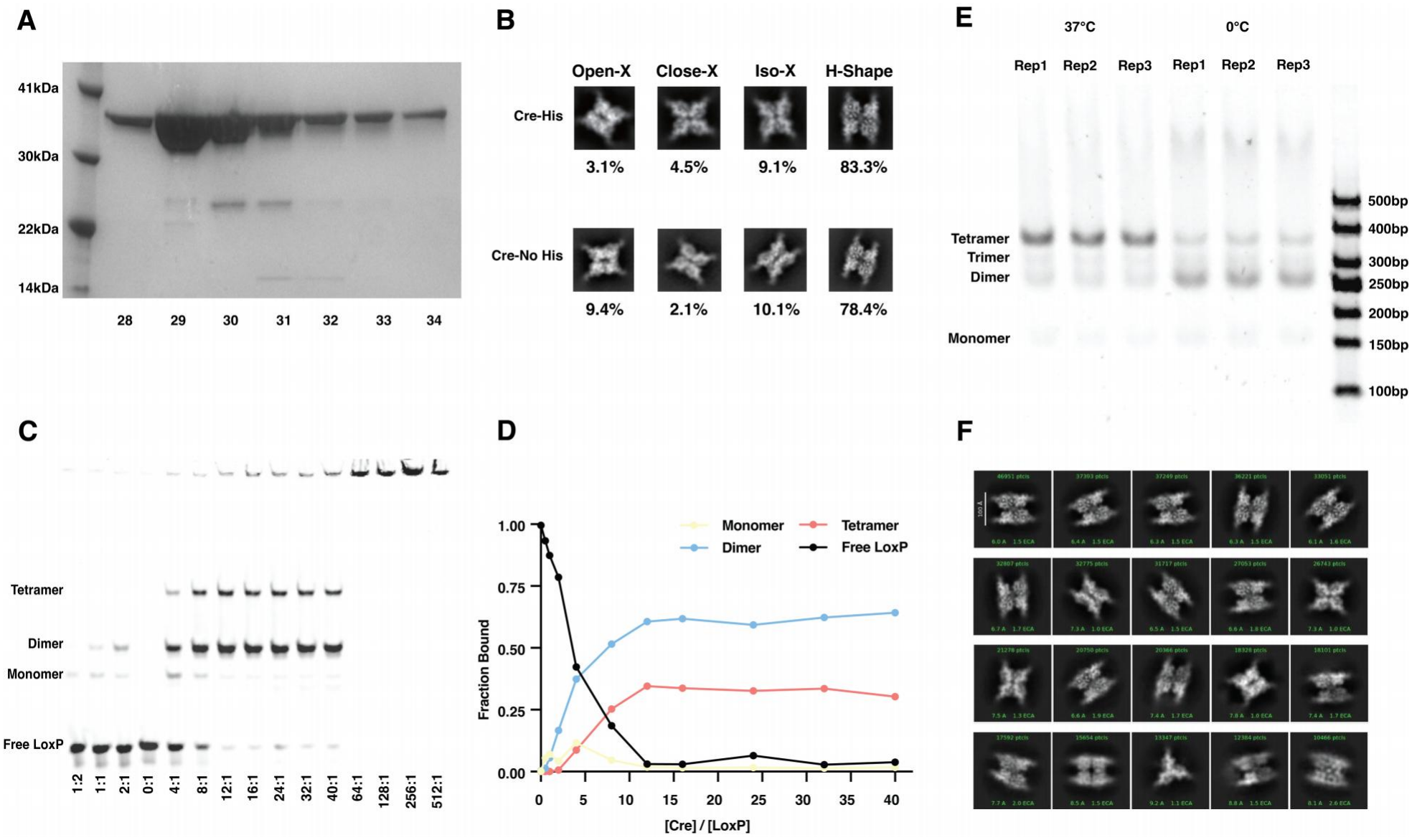
Purification of Cre and preparation of Cre-*loxP* complexes. **(A)** SDS-PAGE analysis of purified Cre using AKTA Purification System. The number below each lane indicates the corresponding elution time (min). **(B)** 2D classification of tetrameric complexes identified in reaction solutions containing either C-terminally His-tagged Cre (top) or His-tag-free Cre (bottom). We performed 2D classification based on 531,504 particles from the His-tagged Cre sample and 100,850 particles from the His-tag-free Cre sample. We incubated 24 μM His-tagged or His-tag-free Cre proteins with 4 μM *loxP* substrates at 37°C for 1 hour for preparing cryo-EM samples. **(C & D)** EMSA of Cre-mediated recombination using varying Cre-to-substrate ratios (C) and the corresponding frequencies of Cre-*loxP* complexes in each reaction solution (D). We kept a constant concentration of *loxP* at 4 nM by varying the concentration of Cre to maintain the desired Cre-to-substrate ratio and performed the reactions at 37 °C for 1 hour. The Cre-to-substrate ratios are indicated below panel C. In panel D, the x-axis represents the Cre–*loxP* ratio, and the y-axis shows the relative frequency of each complex, as defined in the legend. Complex frequencies were estimated from band intensities in panel C, normalized to the total signal of all species—including tetramer, dimer, monomer, and free *loxP*—within each lane. **(E)** EMSA of Cre-mediated recombination with 24 μM Cre and 4 μM *loxP* incubated at 37 (left) or 0 °C (right) for 1 hour. We performed each experiment in triplicate. **(F)** Diverse conformational structures of the Cre–*loxP* complexes formed after incubation of 24 μM Cre with 4 μM *loxP* at 37 °C for 1 hour. We performed 2D classification based on 555,792 particles, with the number of particles corresponding to each Cre–*loxP* complex indicated above each panel (ptcs).

**fig. S2.**
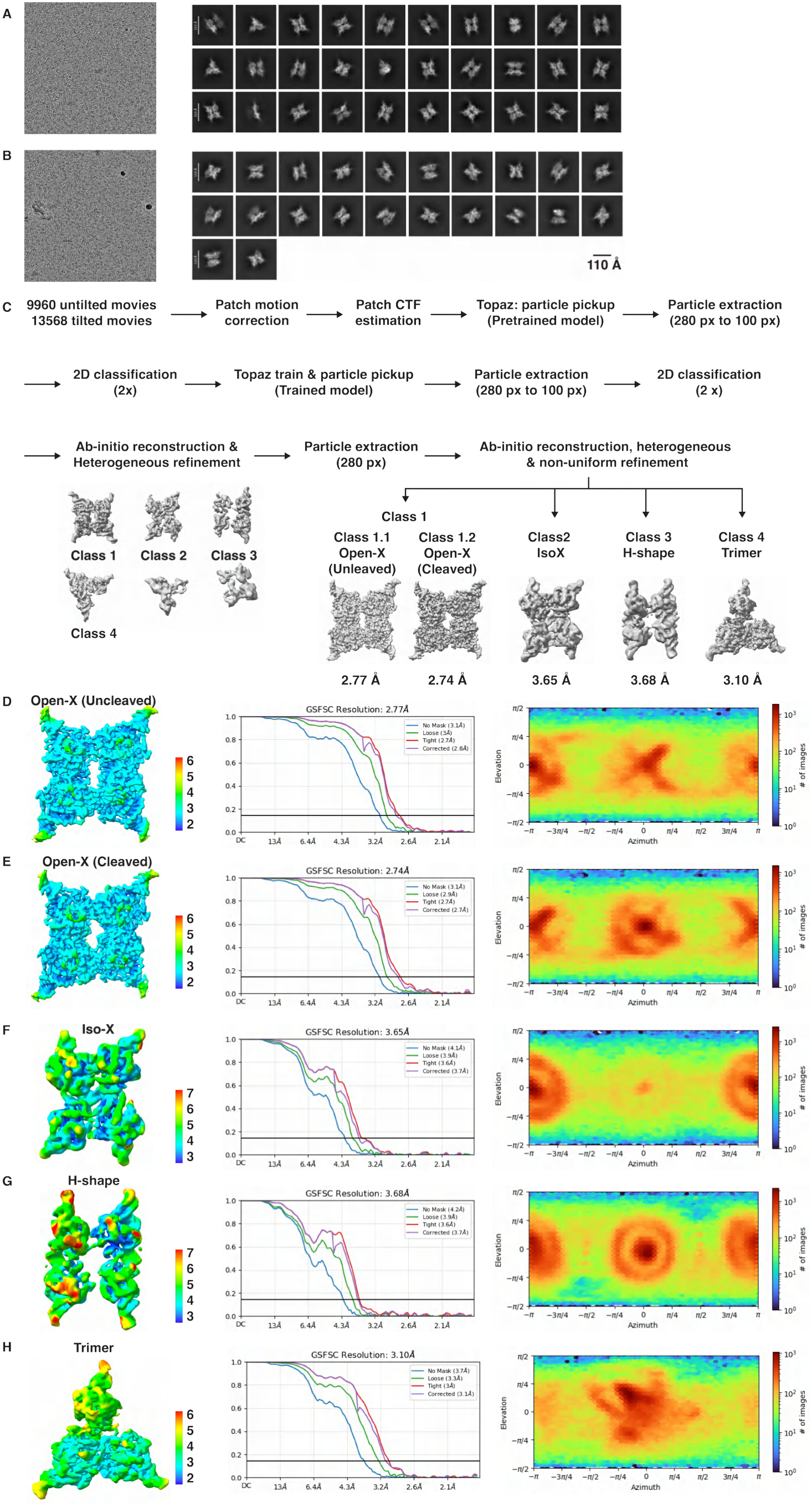
CryoEM data processing of Cre-*loxP* complexes. **(A & B)** Representative micrograph at –1.4 to –2.0 μm defocus (left) and 2D classification of the corresponding particles (right), collected from 9960 untilted (A) and 13568 (B) tilted movies. The scale bar represents 110 Å. **(C)** 2D and 3D processing workflow of particles collected by using CryoEM. *Ab initio* reconstruction and heterogeneous refinement yielded six main complex classes, four of which contained sufficient particles for further structural refinement (classes 1–4). Subsequent *ab initio* reconstruction, along with heterogeneous and non-uniform refinement, resulted in five distinct Cre–*loxP* complex structures with resolutions ranging from 2.74 to 3.68 Å. Class 1 was further divided into two subclasses, class 1.1 and class 1.2, which differed in the orientation of the *loxP* duplexes. Specifically, the GC strands were cleaved in class 1.2, while both GC and AT strands were intact in class 1.1. The designated structure name for each class is indicated above the corresponding structure. **(D-H)** Local resolution (left), GSFS resolution (middle), and orientation distribution (right) of the final reconstructions for uncleaved Open-X (class 1.1), cleaved Open-X (class 1.2), Iso-X (class 2), H-shape (class 3), and trimeric (class 4) complexes. In the left panels, color density ranging from blue to red indicates local resolution, with blue representing higher resolution and red indicating lower resolution. Each middle panel displays the GSFS plot, with global resolution. Each right panel shows the orientation distribution for the final reconstruction.

**fig. S3.**
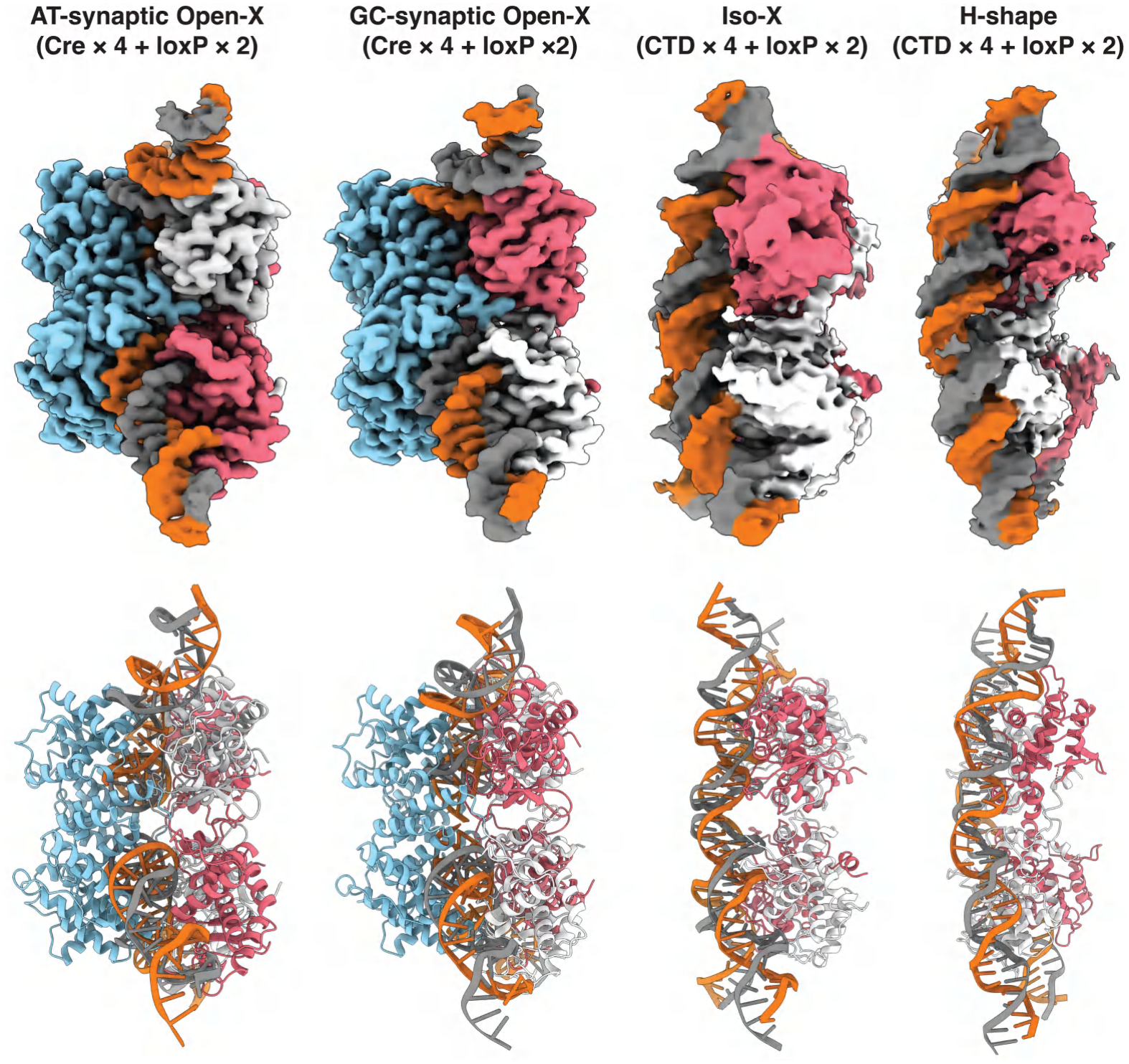
Side views of Cryo-EM maps (top) and refined models (bottom) of four recombination intermediates. NTDs are shown in blue, and CTDs on the GC and AT sides are shown in red and gray, respectively. For detailed modeling steps and structural alignment, see fig. S2 and fig. S4B,C. AT strand and GC strand are shown in gray and orange, respectively.

**fig. S4.**
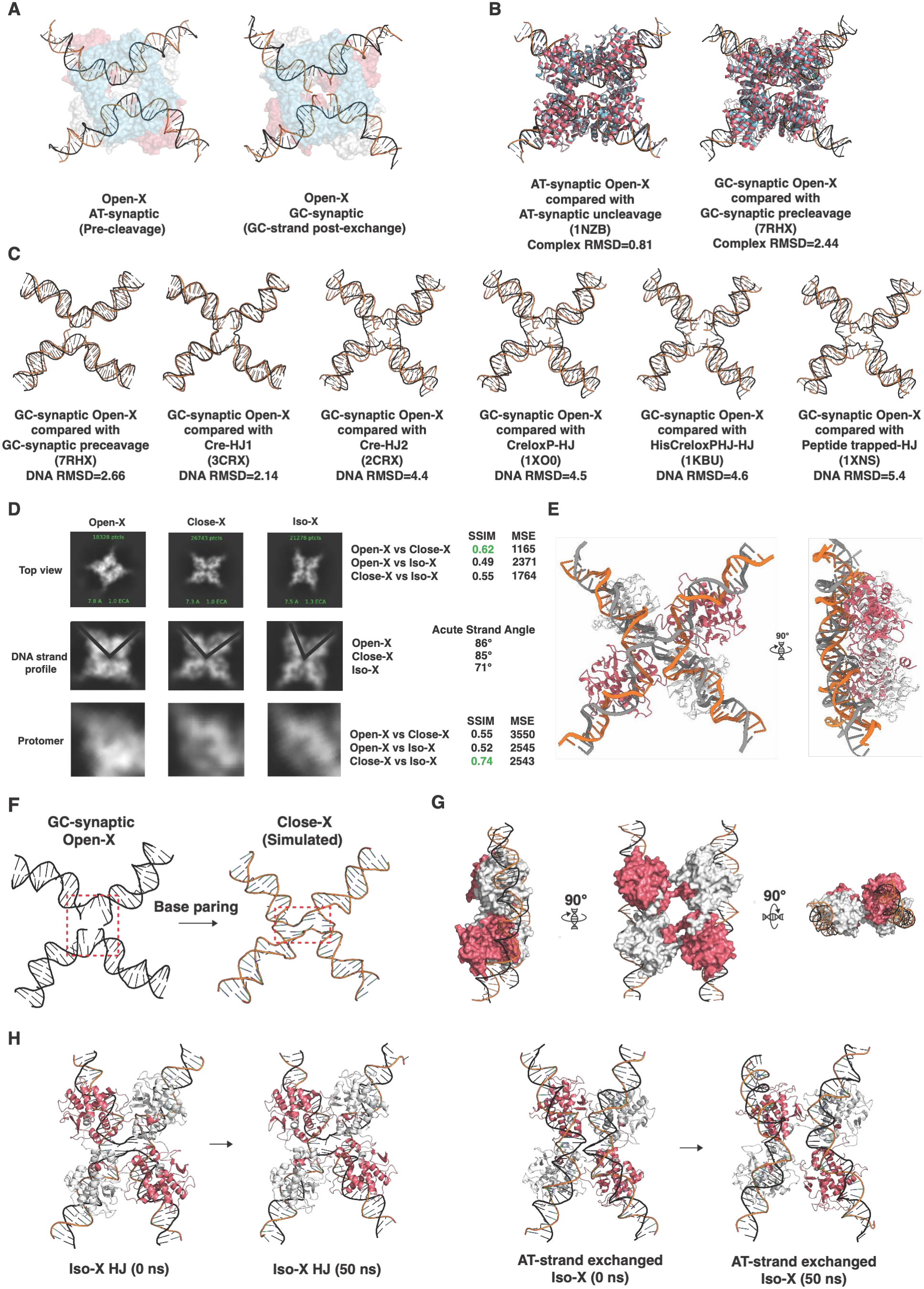
Structural analysis of Open-X, Close-X, Iso-X and H-shape tetrameric complexes. **(A)** 3D models of AT-synaptic and GC-synaptic Open-X structures. In the AT-synaptic Open-X structure (left), the central spacer region of *loxP* remained uncleaved, whereas in the GC-synaptic Open-X structure (right), cleavage and exchange occurred specifically within the GC strands but the resulting strands remained unpaired due to local DNA melting, thereby preserving an open and flexible architecture. The black and orange strands indicate the AT and GC strands, respectively. **(B)** The AT-synaptic and GC-synaptic Open-X structures display high structural similarity to the previously reported uncleaved AT-synaptic complex (PDB id: 1NZB; left) and pre-cleavage GC-synaptic complex (PDB id: 7RHX; right), respectively. The AT-synaptic and GC-synaptic Open-X structures are shown in blue, while the 1NZB and 7RHX structures are depicted in red. **(C)** Superimposition of the GC-synaptic Open-X structure with previously determined structures of the pre-cleavage GC-synaptic complex (7RHX), immobilized Cre-HJ1 (3CRX), Cre-HJ2 (2CRX), Cre-loxPHJ (1XO0), HisCreloxPHJ (1KBU) and peptide-trapped HJ (1XNS). GC-synaptic Open-X was colored orange, while the other structures were colored black. In panels B & C, we used PyMOL to perform structural superimposition and to assess similarity by calculating the corresponding root-mean-square deviation (RMSD), as indicated at the bottom of each panel. For clarity, only the *loxP* duplexes are shown, with protein protomers omitted. **(D)** Pairwise comparisons of the overall structural similarity (top), DNA bending angle of *loxP* duplexes (middle), and structural similarity of the protomers (bottom) among Open-X, Close-X, and Iso-X (as indicated on top of each panel). We used the Python package *Skimage Structure Similarity* to assess the overall structural similarity or protomer similarity among Open-X, Close-X, and Iso-X (**Methods**) by calculating their SSIM (Structural Similarity Index Measure). We checked the validity of each pairwise comparison by calculating the mean standard error (MSE), with MSE values below a defined threshold (0.1) indicating high confidence. We used the Python package *Skimage Morphology seletenize* to determine the DNA bending angle of *loxP* duplexes for each of the three structures (**Methods**). The resulting values are shown on the left side of each panel. **(E)** The simulated 3D model of Close-X. This model was generated by rotating each subunit and the DNA within the Iso-X structure, based on the angular differences observed in the 2D top view (Fig. 1B). **(F)** The Close-X conformation represents a post-cleavage state in which the first pair of DNA strands has undergone exchange to form a HJ. Notably, base pairing across the spacer in the Close-X conformation is re-established, transitioning the central region from a melted state to a re-annealed state (right), as compared to the GC-synaptic Open-X conformation (left). **(G)** The fourth class of tetrameric complexes adopts an H-shape conformation. The four protomers are shown as surface models, with two colored red and the remaining two in grey to enhance visual clarity. **(H)** The Iso-X structure can transition into a conformation similar to the H-shape structure after AT-strand exchange (right) but cannot do it before AT-strand exchange (left). We used GROMACS to perform all-atom molecular dynamic simulations for AT-strand exchanged (right) and unexchanged (left) Iso-X, spanning from 0 ns to 50 ns (see “Methods”).

**fig. S5.**
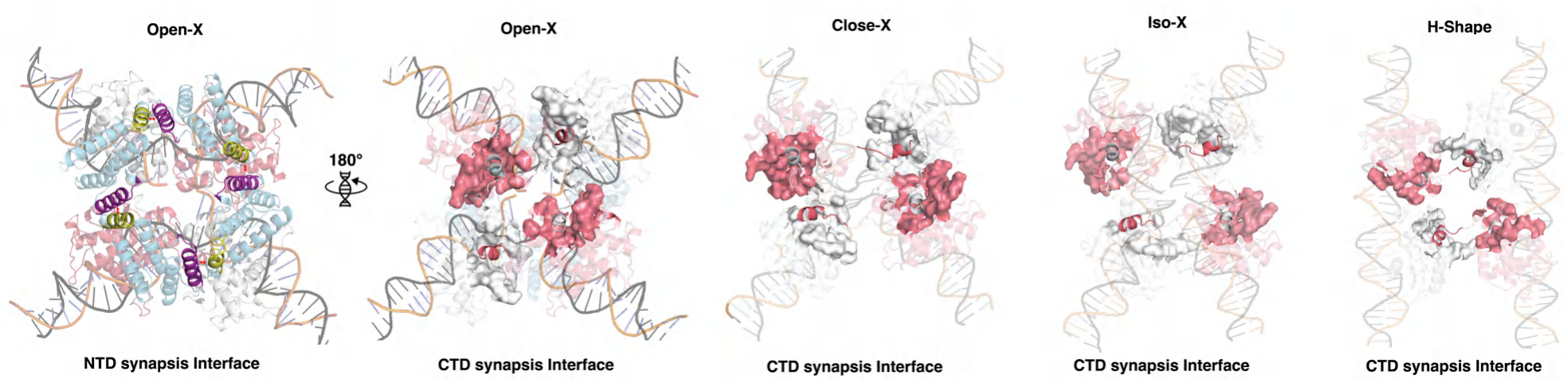
The Open-X structure was stabilized by synapsis of both NTDs and CTDs, whereas the Close-X, Iso-X, and H-shape structures were stabilized exclusively by CTD synapsis. The αA of one NTD and the αE of its neighboring NTD, which mediate NTD synapsis through reciprocal interactions, were colored yellow and purple, respectively. The C-terminal tail (αN), shown in red or grey, from one CTD and the hydrophobic pocket, depicted in grey or red, from the adjacent CTD—both mediating CTD synapsis—are illustrated as cartoon and surface representations, respectively.

**fig. S6.**
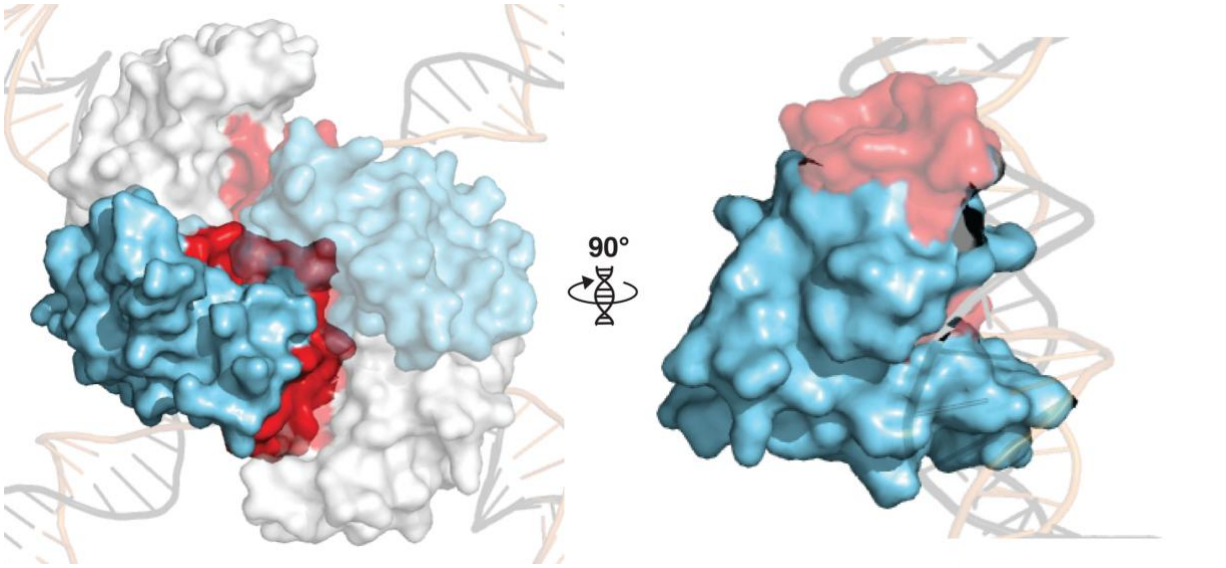
Steric clashes observed in the Close-X structure: among the bound N-terminal domains (NTDs) on the left, and between the NTD and DNA strands on the right. NTDs from the GC and AT sides are depicted in blue and grey, respectively, with steric clashes highlighted in red. For clarity, only one NTD is displayed in the right panel, and all CTDs are hidden in both panels.

**fig. S7.**
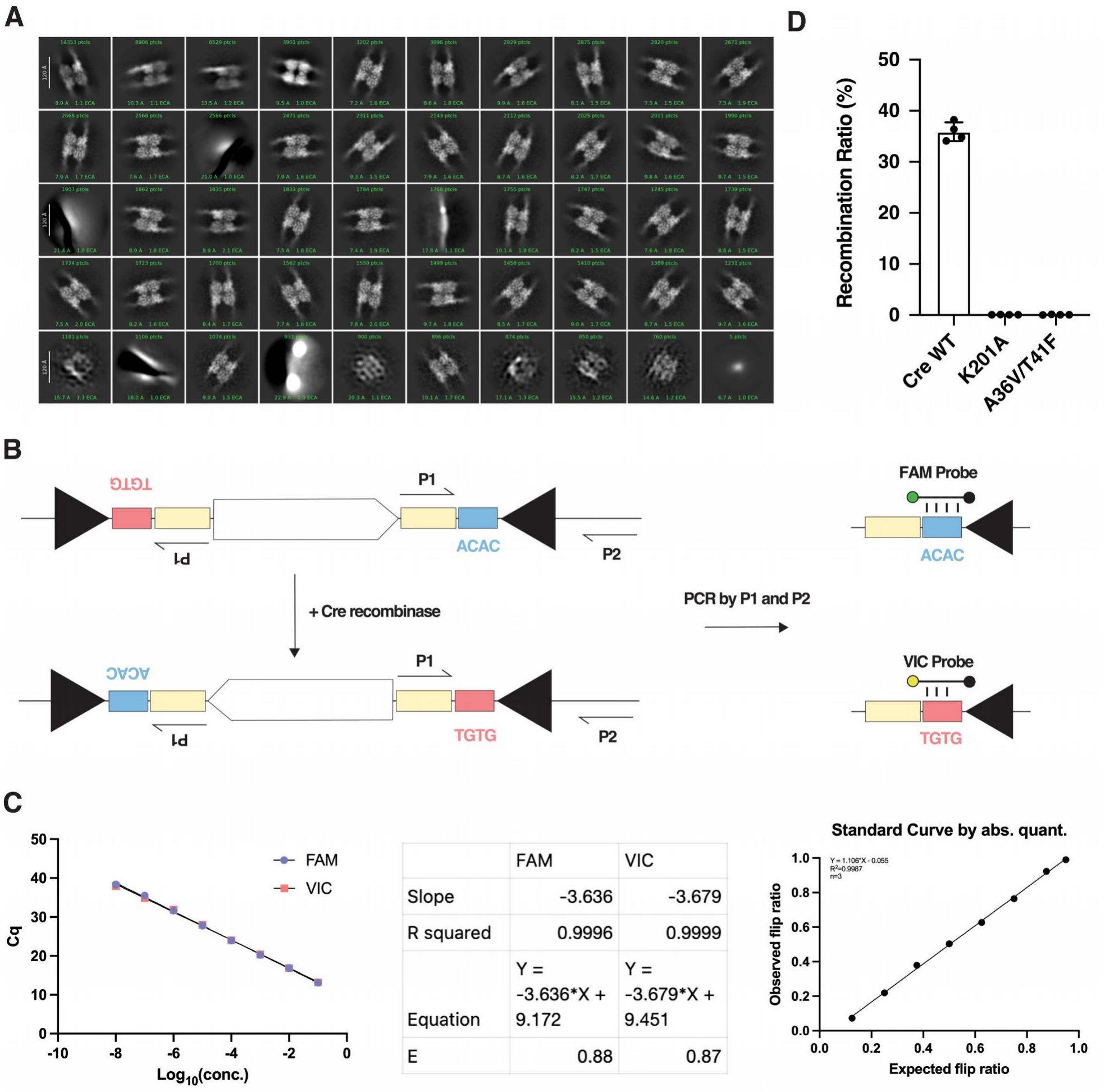
The A36V/T41F variant exhibits impaired NTD synapsis and fails to mediate recombination of the normal *loxP* substrate. **(A)** The A36V/T41F variant exclusively formed NTD-desynapsed H-shape structures and failed to produce NTD-synapsed Open-X complexes with the *loxP* 0-20 substrate. We incubated 24 μM A36V/T41F with 4 μM of normal loxP substrate at 37 °C for 1 hour to prepare samples. We performed 2D classification based on 24819 particles and each panel represents a distinct class of particles exhibiting similar structural features. **(B)** A schematic illustration depicting the quantification of recombination efficiency using quantitative PCR. The *loxP* substrates are linear DNA fragments containing two head-to-head *loxP* sites separated by an 809-bp DNA fragment (left panel). Cre-mediated recombination inverts the DNA fragment located between the two *loxP* sites (left panel), thereby changing the 4-bp DNA sequence from ACAC to TGTG immediately following a 24-bp DNA sequence, which serves as an annealing site for primer P1. Another primer, P2, was designed 8-bp downstream of P1. Additionally, we designed a pair of FAM and VIC probes that can anneal specifically to the 4-bp sequences ACAC and TGTG, respectively. The FAM probe emits green fluorescence (*λe* = ∼517nm), while the VIC probe emits yellow fluorescence (*λe* = ∼551 nm). The FAM probe was labeled with FAM fluorophore at the 5’ terminal and a minor groove binder (MGB) at the 3’-terminal, whereas the VIC probe was labeled with VIC fluorophore at its 5’ terminal and MGB at its 3’ terminal. MGB can quench the fluorescence of FAM or VIC when they are close to each other. We used the primers P1 and P2, to perform PCR in the presence of both FAM and VIC probes. Upon annealing of P1 to the DNA substrate, amplification results in the activation of the FAM probe’s fluorophore by removing MGB, thereby producing green fluorescence. Conversely, when P1 anneals to the recombination product, the fluorophore of the VIC probe is activated by removing MGB, leading to yellow fluorescence. The absolute quantities of both substrates and recombination products can be estimated based on changes in green and yellow fluorescence intensities. **(C)** Quantification of Cre-mediated recombination ratio by quantitative PCR. The left panel shows the relationship between the quantification cycle (Cq) on the y-axis and the concentration of unrecombined (blue cricle, FAM) or recombined (red square, VIC) DNA on the x-axis. The middle panel presents the corresponding statistical parameters, where E represents amplification efficiency. The right panel displays the correlation between the expected and observed recombination ratios. We generated the expected ratios by mixing recombined and unrecombined DNA substrates at defined proportions, while the observed ratios were calculated from the DNA quantities determined using the equations provided in the middle panel. **(D)** Wild-type Cre efficiently recombines the *loxP* substrate, whereas the K201A and A36V/T41F mutants exhibit no detectable recombination activity. We incubated 24 μM protein with 4 μM linear substrate at 37 °C for 1 hour and measured the recombination ratio by qPCR as described in panels B & C (also see “**Methods”**).

**fig. S8.**
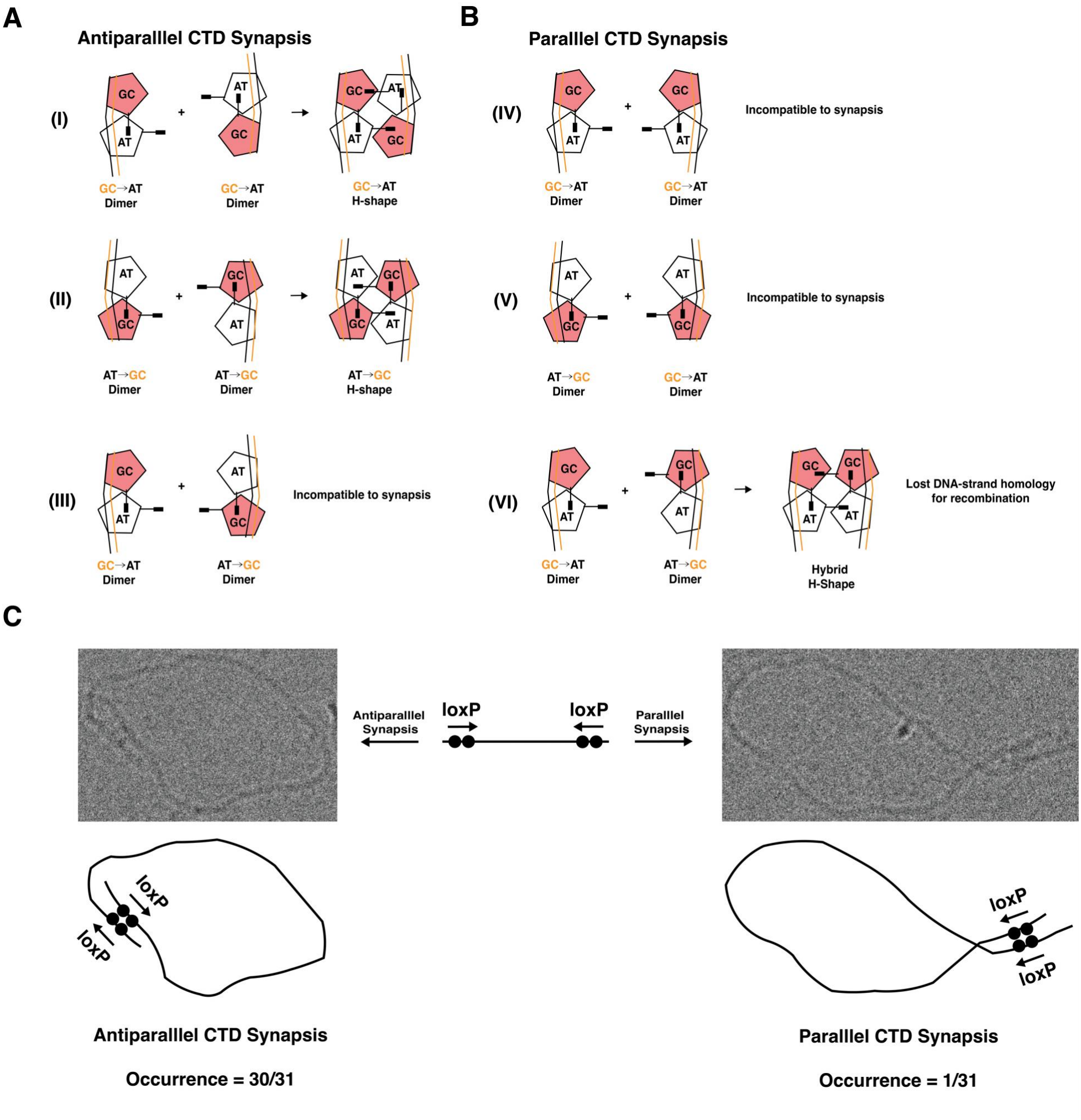
Assembly of GC→AT/AT→GC dimers into a tetramer. **(A & B)** Assembly of tetrameric Cre-*loxP* complexes through antiparallel and parallel CTD synapsis. Panel A illustrates the tetrameric assembly formed by two GC→AT dimers (I), two AT→GC dimers (II), or one GC→AT and one AT→GC dimer (III), with the two *loxP* sites arranged in an antiparallel orientation. The assembly of one GC→AT and one AT→GC dimer into an antiparallel tetramer is prevented by incompatibility in CTD synapsis, specifically due to disrupted interactions between the C-terminal tail (αN) of one CTD and the hydrophobic pocket of the adjacent CTD, as shown in subpanel III of Panel A. Similarly, such incompatibility prevents the formation of parallel tetramers by two GC→AT dimers (IV) or two AT→GC dimers (V), as depicted in Panel B. Although a tetramer composed of one GC→AT and one AT→GC dimer can theoretically assemble with parallel loxP sites (VI), this configuration occurs at an extremely low frequency and is functionally inactive due to a high reverse reaction energy barrier, as reported in previous studies (see main text). **(C)** Tetrameric Cre–*loxP* complexes rarely form via parallel CTD synapsis. We incubated 24 μM Cre with 4 μM linear DNA fragments containing two head-to-head *loxP* sites separated by an 809-bp DNA fragment at 37 °C for 1 hour, and used the resulting reaction mixtures to prepare samples for cryo-EM particle collection. Notably, tetrameric complexes are expected to assemble through antiparallel CTD synapsis when the two ends of the linear DNA are oriented in opposite directions (left panel), and through parallel CTD synapsis when the ends are aligned in the same direction (right panel). The top middle panel depicts the orientation of the two *loxP* sites in the linear DNA substrate. The top left and top right panels show representative particles of tetrameric complexes assembled via antiparallel and parallel CTD synapsis, respectively, while the bottom left and bottom right panels present the corresponding schematic illustrations and the numbers of such particles among the total of 31.

**fig. S9.**
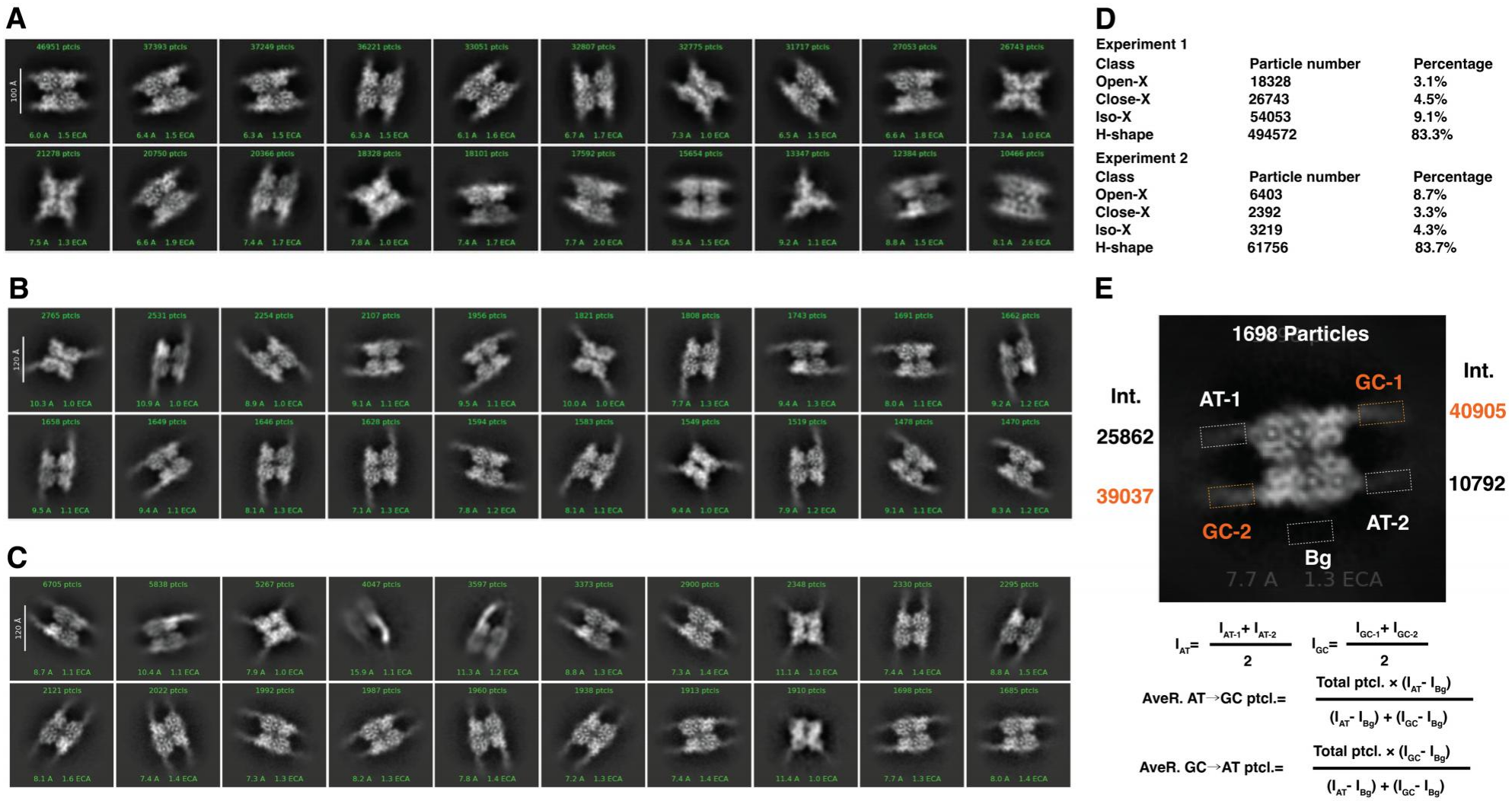
Estimation of the frequency of Cre-product complexes after the recombination reaction. **(A-C)** Top 20 classes based on 2D classifications of particles from the following reaction solutions: wild-type Cre with the normal *loxP* substrate (A, Fig. 1A), wild-type Cre with the *loxP* 0-20 substrate (B, Fig. 3C), and mutant K201A with the *loxP* 0-20 substrate (C), respectively. **(D)** The particle numbers (middle column) and corresponding frequencies (right column) for each class of tetrameric complex (left column), based on two independent experiments (Experiment 1 and Experiment 2), from the 2D classification of Cre-*loxP* complex particles formed by wild-type Cre and the normal *loxP* substrate. **(E)** The strategy used to quantify the frequencies of GC→AT and AT→GC H-shape structures based on the grayscale intensity (electron density) of the DNA arms in H-shape 2D class averages. The two DNA arms near the α-helices αJ and αM—appearing as “two dots”—originate from AT→GC H-shape complexes and are labeled as AT arms, while the arms farther from these helices come from GC→AT H-shape complexes and are labeled as GC arms. We used ImageJ to measure the grayscale intensity of each AT or GC arm and calculated the frequency of AT→GC or GC→AT H-shape complexes by dividing the intensity of the respective arms by the total density of all four arms (**Methods**). Detailed data processing is shown at the bottom of the panel. To remove background noise, we made a rectangular selection adjacent to the H-shape complex (labeled Bg), with an area matching that of each DNA arm used in the density calculation. Note that I_AT_ and I_GC_ denote the total grayscale intensities of the AT and GC arms, respectively, while I_AT-1_, I_AT-2_, I_GC-1_ and I_GC-2_ represent the grayscale intensities of the individual arms AT-1, AT-2, GC-1, and GC-2, respectively. I_Bg_ represents the grayscale intensity of background noise. Note that the 2D class averages are bottom views.

**fig. S10.**
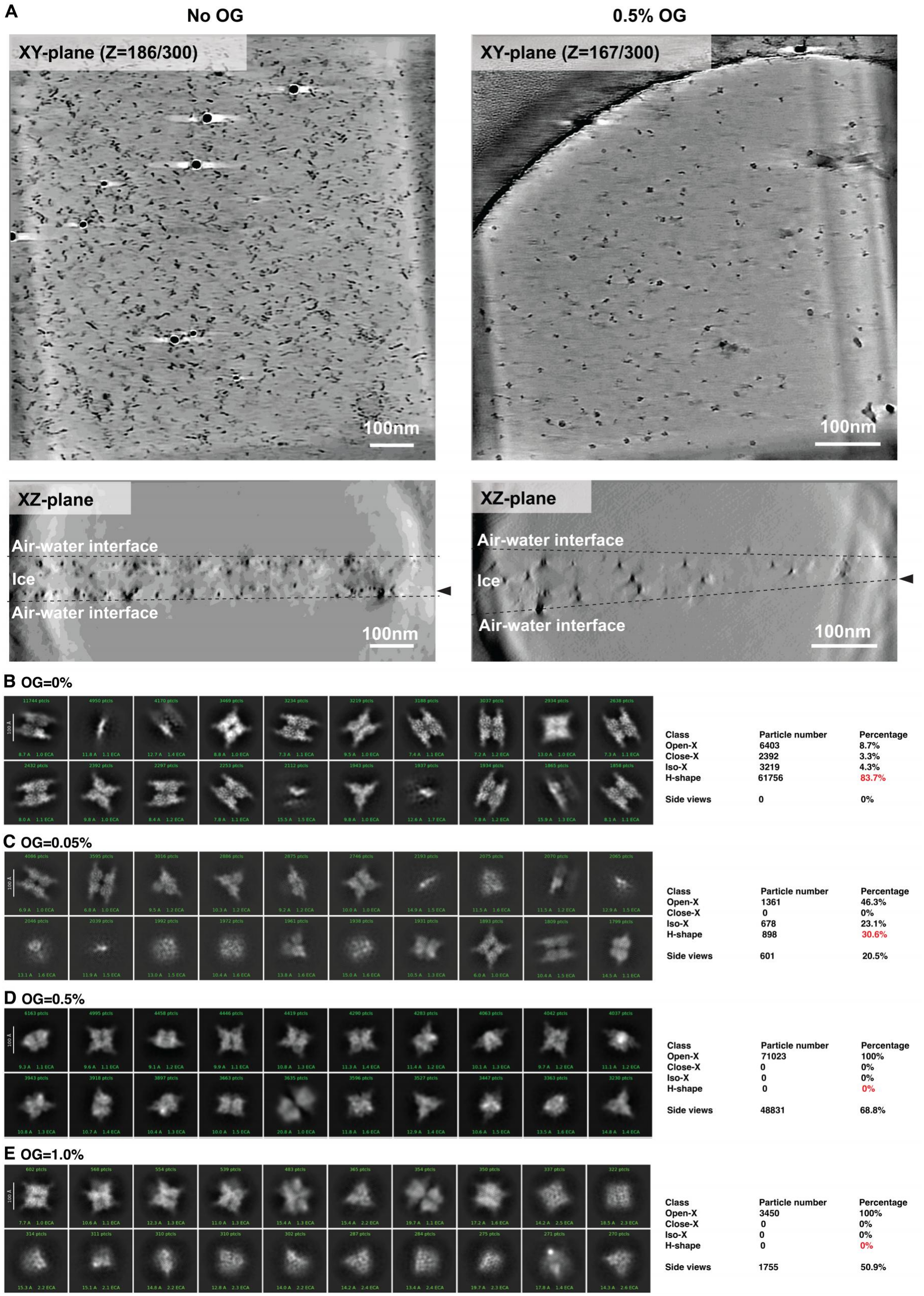
Addition of OG to the reaction mixture reduced the air-water surface exposure and the frequency of H-shape complexes. (**A**) Slices through representative cryo-tomograms showing a distinct distribution of NTD-synapsis-defective A36V Cre protein with substrate within vitreous ice layer in absence (left) or presence (right) of 0.5% (v/v) OG. See Methods for details. Shown are projections of 0.95 nm. The corresponding XZ slices are shown on the bottom. The air-water interfaces were manually marked by dashed lines, and the Z positions of the corresponding XY slices (top) are indicated by arrowheads. Scale bars: 100 nm. **(B-E)** After incubating Cre and the *loxP* substrate at a molar ratio of 6:1 at 37 °C for 1 hour, we added 0% (C), 0.05% (D), 0.5% (E), and 1.0% OG (F) to the reaction mixtures to prepare samples for particle collection using cryo-EM. The left portion of each sub-panel shows the top 20 classes based on 2D classifications of particles from each sample, while the right portion shows the number of particles (middle column) and their corresponding frequencies (right column) for each class of tetrameric complexes (left column). The bottom row indicates the number of particles in the side-view orientation. The frequency of each class of four tetrameric complexes was calculated excluding particles in the side-view orientation.

**fig. S11.**
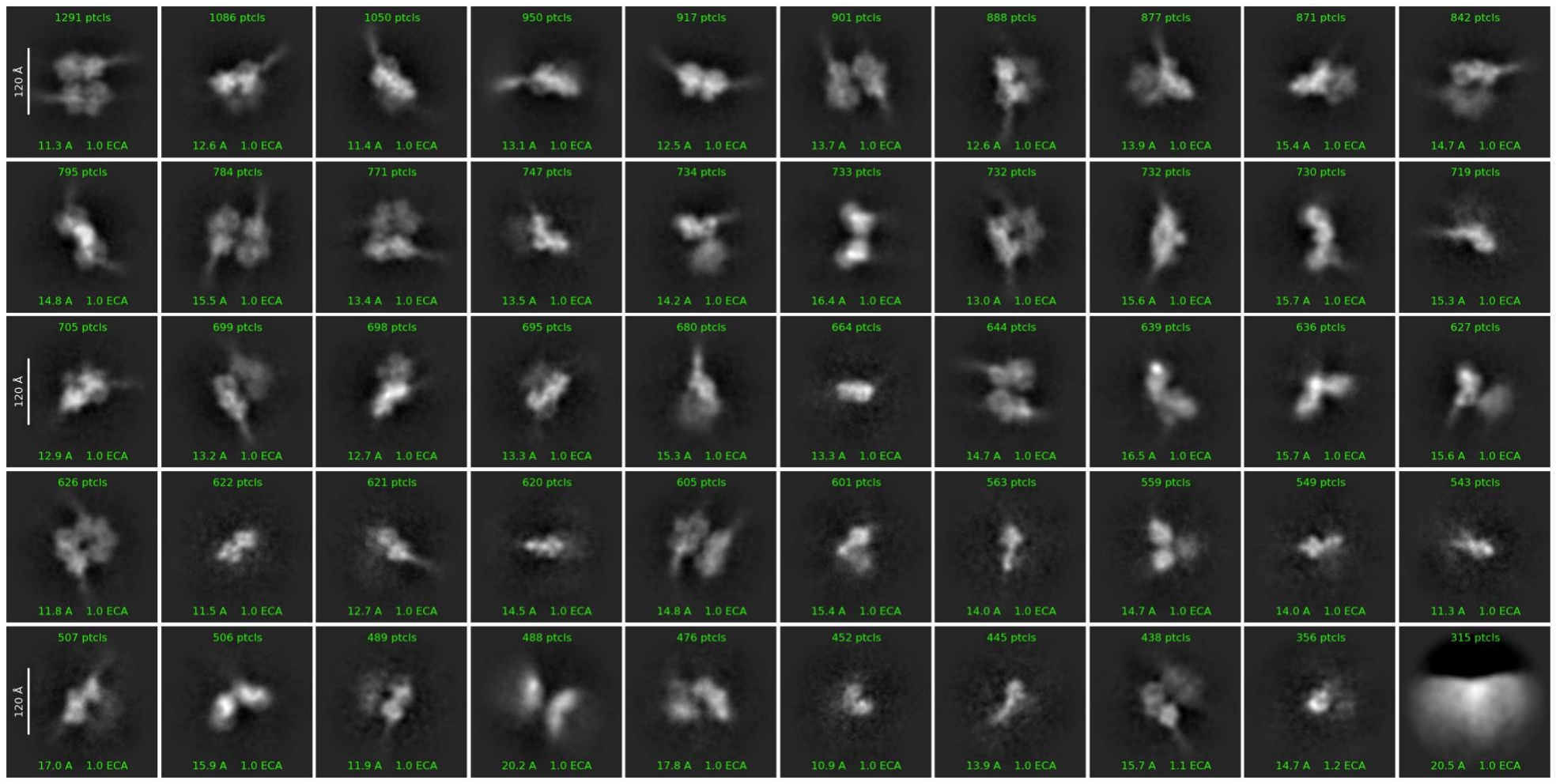
The addition of OG to the reaction mixture containing the A36V/T41F Cre mutant and the *loxP* 0–20 substrate induced the formation of NTD-bound H-shaped tetramers. We incubated 24 μM of the NTD-synapsis-defective Cre mutant (A36V/T41F) with 4 μM of the *loxP* 0–20 substrate at 37 °C for 1 hour. For cryo-EM data collection, the sample was prepared in the presence of 0.5% OG (**Methods**). Each subpanel presents one of the top 50 classes obtained from 2D classification of a total of 8,450 particles.

**fig. S12.**
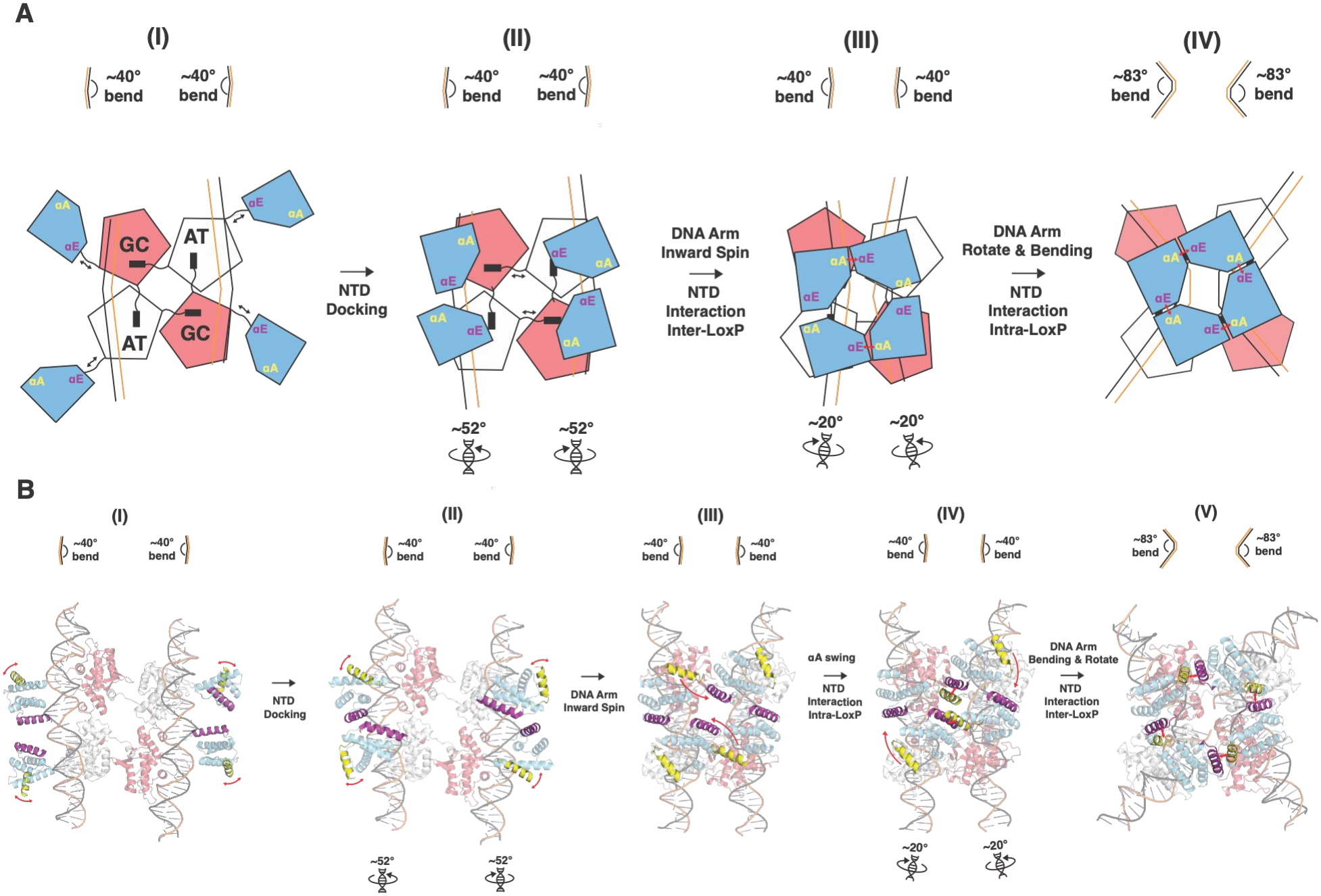
Putative conformational transition from the H-shape tetramer to the Open-X tetramer. **(A)** A simulated schematic illustration of the transition of H-shape tetramers into Open-X tetramers through NTD binding, rotation of *loxP* duplexes, NTD synapsis, and DNA bending. The bending and rotation degrees of *loxP* duplexes are indicated above and below the corresponding panels, respectively. Each black rectangular tail represents αN from the CTD. Note that the double-headed arrows in the two leftmost panels indicate that the NTD undergoes dynamic motion in solution, rendering it invisible in cryo-EM reconstructions. **(B)** Simulated detail conformational transition from the H-shape tetramer to the Open-X tetramer. In H-shape complexes, each DNA duplex rotates inward by approximately 52° (step I), facilitating αA–αE interactions between adjacent NTDs on both different and the same *loxP* molecules (steps II and III; **Movie S5**). The cooperative assembly of all four NTDs in H-shape complexes induces an ∼83° bend in the DNA (step IV), leading to the formation of the Open-X conformation (step V; Movie S6). αΑ and αE are highlighted by yellow and magenta. The degree of bending in each *loxP* duplex is indicated above each panel. To obtain the model of NTD-bound H-shape complexes (II), we aligned the NTD-invisible (unbound) H-shape tetramer (Fig. 1C) with the NTD-bound dimer model (PDB: 7RHZ) to ensure the proper binding of NTDs to the *loxP* duplexes. The resulting 3D model was then used to generate the model of the NTD-visible (unbound) H-shape complexes (I) by disrupting the interactions between the NTDs and the *loxP* sites. To generate the NTD-bound H-shape complex allowing inter-*loxP* αA-αE interaction (III), we rotated the two Cre–*loxP* dimers of NTD-bound H-shape complex toward each other by ∼52°. We then rotated αA to enable the interactions between αA (yellow) and αE (purple) from different *loxP* sites (IV). Note that the double-headed arrows indicate that the NTD undergoes dynamic motion in solution, rendering it invisible in cryo-EM reconstructions.

**fig. S13.**
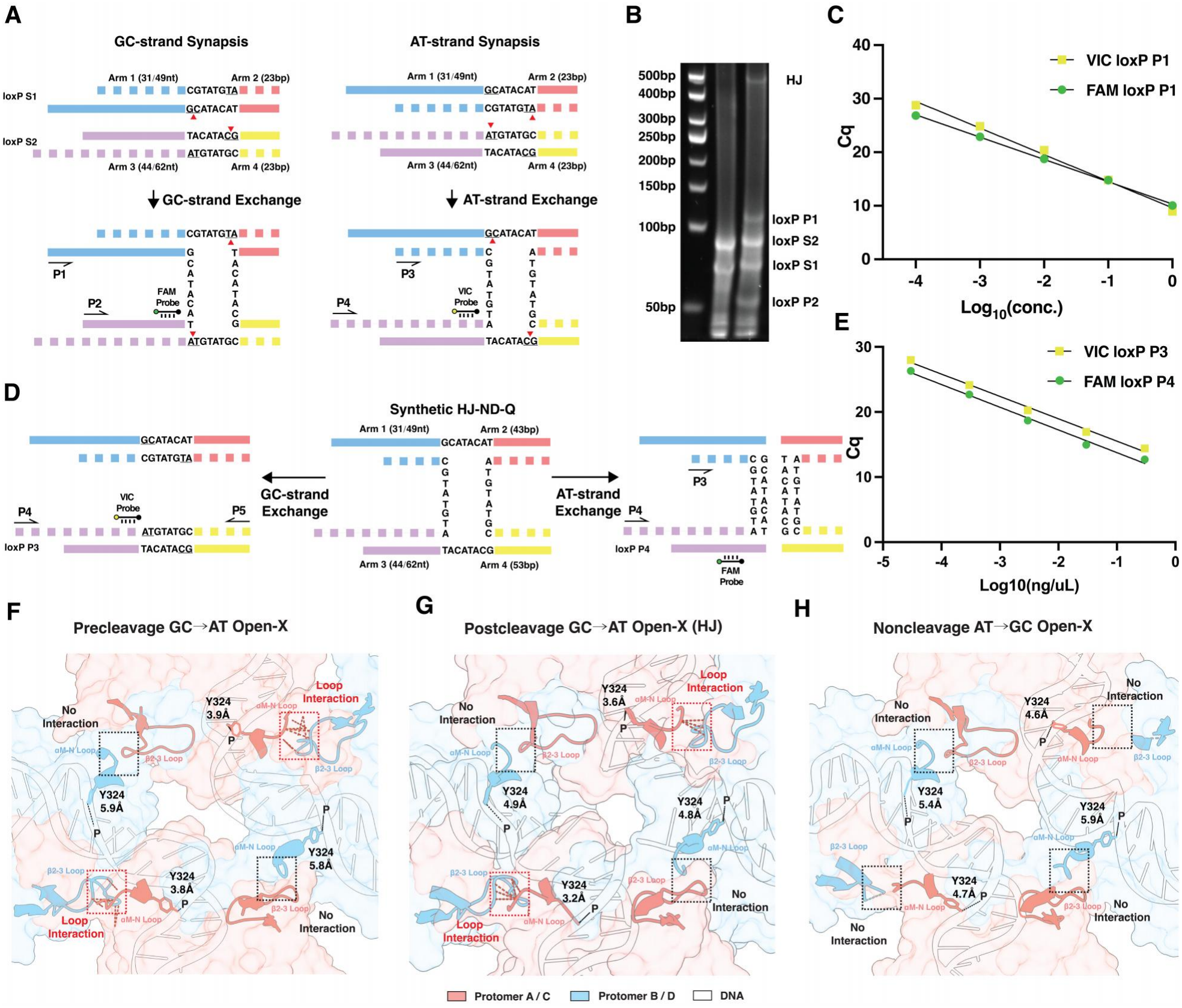
The first-strand exchange is highly efficient in the GC→AT Open-X conformation but inefficient in the AT→GC conformation. **(A)** Synthetic *loxP* substrates *loxP* S1 and *loxP* S2 were designed to quantify the preference for first-strand exchange at the GC-strand (left) or AT-strand (right). Each substrate carries distinct flanking sequences: arms 1 (blue) and 2 (red) for *loxP* S1, and arms 3 (pink) and 4 (yellow) for *loxP* S2. We generated these substrates by annealing complementary oligonucleotides that bear a unique 5’ overhang on the GC strand (*loxP* S1) or AT strand (*loxP* S2; **Methods**). To selectively amplify recombination products, we designed primer pairs P1/P2 to exclusively amplify the GC-strand exchange product (middle left and bottom right) and P3/P4 to specifically amplify the AT-strand exchange product (middle right and bottom left). The detection probes—FAM and VIC—each contain a 19-nucleotide sequence complementary to the GC strand or AT strand, respectively. Both probes carry a minor groove binder (MGB) at the 3’ end and a fluorophore at the 5’ end (FAM for the GC-strand probe; VIC for the AT-strand probe). We performed quantitative PCR using primers P1/P2 with the FAM probe to measure exchanged GC-strand concentrations and primers P3/P4 with the VIC probe to measure exchanged AT-strand concentrations (**Methods**). **(B)** Native PAGE analysis of *loxP* S1 and *loxP* S2 mixtures before (left lane) and after (right lane) reaction with Cre recombinase. We incubated a 1:1 molar mixture of *loxP* S1 and *loxP* S2 (4 μM total) with 24 μM wild-type Cre at 22°C for 1 h to generate HJ intermediates. We then treated the reaction mixture with 0.1% SDS and 2 mg/mL Proteinase K at 50°C for 20 min to remove Cre protein. Labeled bands correspond to HJ, *loxP* S1, *loxP* S2, and recombination products *loxP* P1 and *loxP* P2. **(C)** The relationship between the quantification cycle (Cq) on the y-axis and the concentration of exchanged GC-strand (green, FAM) or exchanged AT-strand (yellow, VIC) DNA on the x-axis. We generated the standard by the purified recombination product loxP P1, which contains both exchanged GC and AT strands. We performed all measurements in triplicate. R^2^ of FAM and VIC are 0.997 and 0.9927, respectively. **(D)** Design of the synthetic ND-HJ-q substrate for independently quantifying second-strand exchange on the GC and AT strands. GC-strand exchange generates *loxP* P3 (left), which primers P4/P5 selectively amplify and the VIC probe detects. AT-strand exchange generates *loxP* P4 (right), which primers P3/P4 selectively amplify and the FAM probe detects. See panel A for arm annotations and the color legend. **(E)** Relationship between quantification cycle (Cq) and the logarithm of DNA concentration for the GC-strand exchange product *loxP* P3 (yellow, VIC) and the AT-strand exchange product *loxP* P4 (green, FAM). We generated standard curves using serial dilutions of purified *loxP* P3 and *loxP* P4. We quantified *loxP* P3 using primers P4/P5 with the VIC probe and *loxP* P4 using primers P3/P4 with the FAM probe. We performed all measurements in triplicate. The FAM and VIC standard curves had R² values of 0.9904 and 0.9926, respectively. (F-H) Loop interactions between the αM–N and β2–3 loops in intra- and inter-*loxP* protomers influence the distances between Y324 and the cleavage sites in the precleavage GC→AT Open-X (F), post-cleavage GC→AT Open-X HJ (G), and noncleavage AT→GC Open-X (H) conformations. The αM–N and β2–3 loops from the primed and inactive protomers are colored red and blue, respectively. Dashed lines between the αM–N and β2–3 loops indicate interactions, highlighted by a dashed rectangle. The distance between the active site residue Y324 and the cleavage site is labeled below Y324.

**fig. S14.**
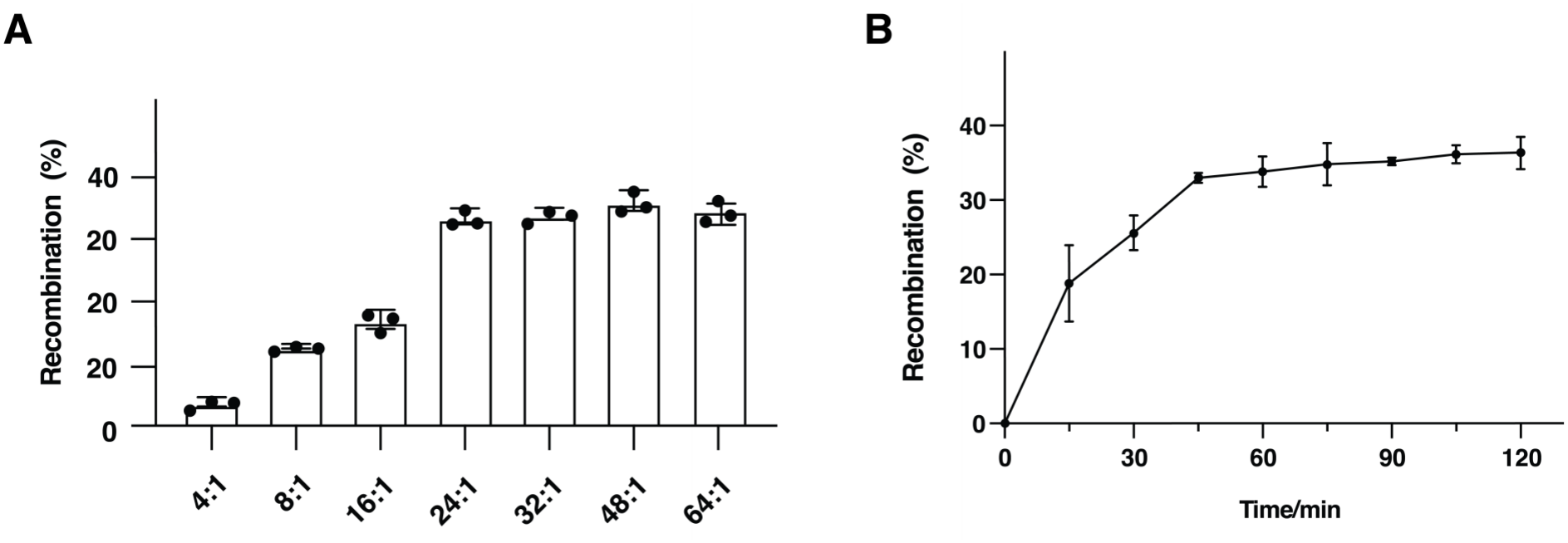
*In vitro* Cre-*loxP* recombination didn’t approach 100%. We measured the *in vitro* recombination efficiency by mixing 4nM *loxP* with varying concentrations of Cre at 37 °C for one hour **(A)** and with 80 nM Cre at 37 °C for different durations **(B)**. We quantified recombination efficiency using real-time quantitative PCR as described in **fig. S7** (see also Methods).

**fig. S15.**
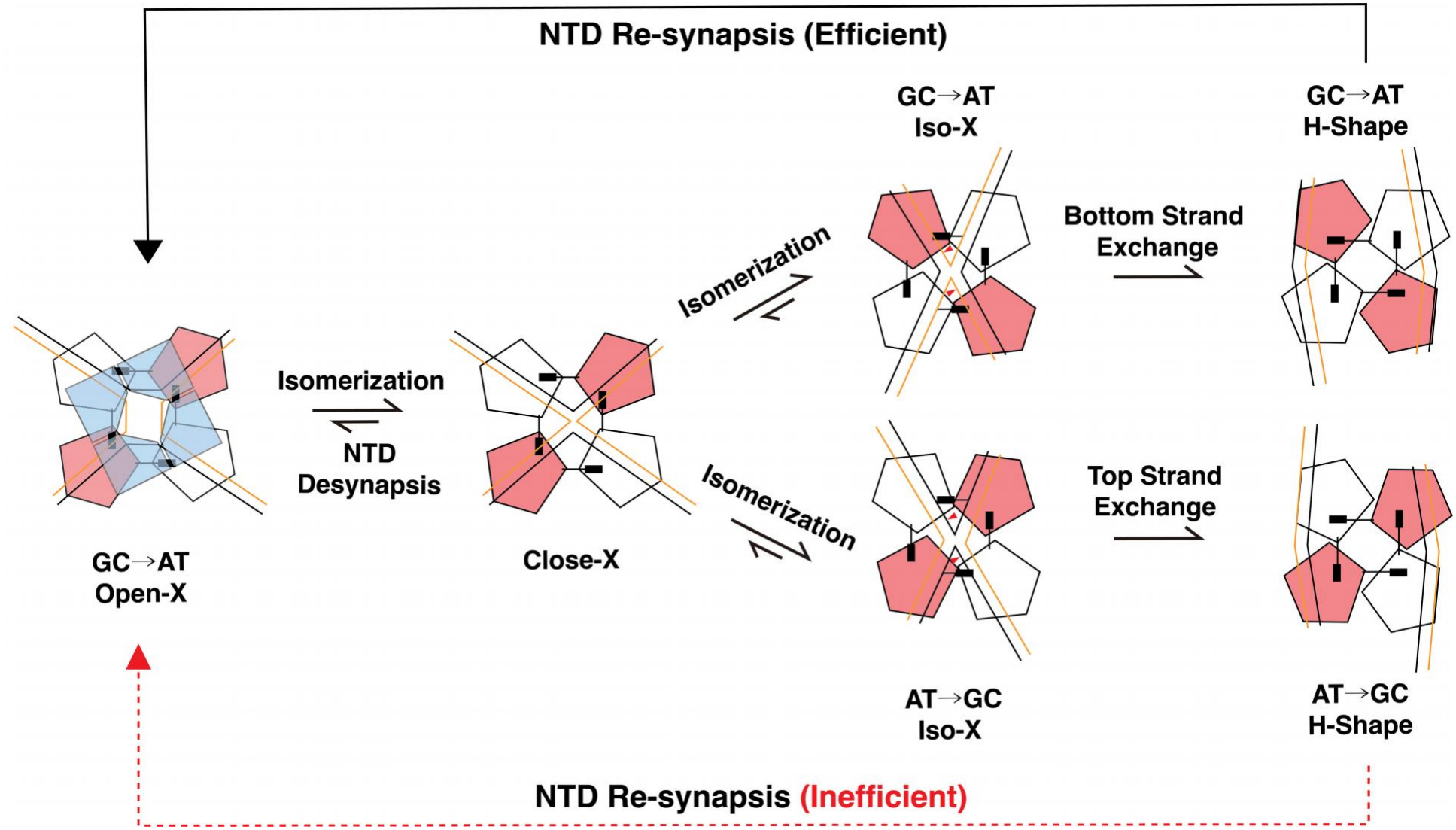
A schematic illustration depicting the isomerization of the GC→AT Open-X state into either the GC→AT or AT→GC Iso-X states via the Close-X intermediate. The blue pentagon represents NTD, whereas the red-filled and open pentagons denote CTD bound to the Cre-binding half-site adjacent to the GC and AT sides of the spacer, respectively. Each black rectangular tail corresponds to the αN helix from the CTD. Red triangles in Iso-X refer to the cleavage sides on DNA. See text for details.

## Supplementary Tables

**Table S1.** Cryo-EM data collection and processing.

| Dataset | Cre-DNA complex |  |  |  |  |
|---|---|---|---|---|---|
| Structure | Open-X (AT→GC) | Open-X (GC→AT) | Iso-X | H shape | Trimer |
| EMDB | EMD-67017 | EMD-67021 | EMD-67022 | EMD-67023 |  |
| PDB | 9XM9 | 9XMD |  |  |  |
| Data collection and processing |  |  |  |  |  |
| Magnification | 130,000× | 130,000× | 130,000× | 130,000× | 130,000× |
| Voltage (kV) | 300 | 300 | 300 | 300 | 300 |
| Electron exposure (e<sup>–</sup>/Å<sup>2</sup>) | 50 | 50 | 50 | 50 | 50 |
| Defocus range (μm) | -1.5 – -2.0 | -1.5 – -2.0 | -1.5 – -2.0 | -1.5 – -2.0 | -1.5 – -2.0 |
| Pixel size (Å) | 0.92 | 0.92 | 0.92 | 0.92 | 0.92 |
| Symmetry imposed | C1 | C1 | C1 | C1 | C1 |
| Final particle images (no.) | 328,463 | 327,785 | 365,943 | 473,194 | 249,196 |
| Map resolution (Å) | 2.77 | 2.74 | 3.65 | 3.68 | 3.1 |
| FSC threshold | 0.143 | 0.143 | 0.143 | 0.143 | 0.143 |
| Refinement |  |  |  |  |  |
| Model resolution (Å) | 2.8/3.0 | 2.7/3.0 |  |  |  |
| FSC threshold | 0.143/0.5 | 0.143/0.5 |  |  |  |
| Map sharpening *B* factor (Å<sup>2</sup>) | 89.8 | 87.9 |  |  |  |
| Model composition |  |  |  |  |  |
| Non-hydrogen atoms | 13,841 | 13,864 |  |  |  |
| Protein residues | 1,313 | 1,323 |  |  |  |
| Nucleotides | 168 | 167 |  |  |  |
| *B* factors (Å<sup>2</sup>) |  |  |  |  |  |
| Protein | 46.66 | 42.11 |  |  |  |
| Nucleotide | 44.02 | 36.36 |  |  |  |
| R.m.s. deviations |  |  |  |  |  |
| Bond lengths (Å) | 0.004 | 0.005 |  |  |  |
| Bond angles (°) | 0.754 | 0.830 |  |  |  |
| Validation |  |  |  |  |  |
| MolProbity score | 1.73 | 1.74 |  |  |  |
| Clashscore | 9.16 | 8.93 |  |  |  |
| Poor rotamers (%) | 0 | 0.00 |  |  |  |
| Ramachandran plot |  |  |  |  |  |
| Favored (%) | 96.39 | 96.12 |  |  |  |
| Allowed (%) | 3.54 | 3.65 |  |  |  |
| Disallowed (%) | 0.08 | 0.23 |  |  |  |

**Table S2.**
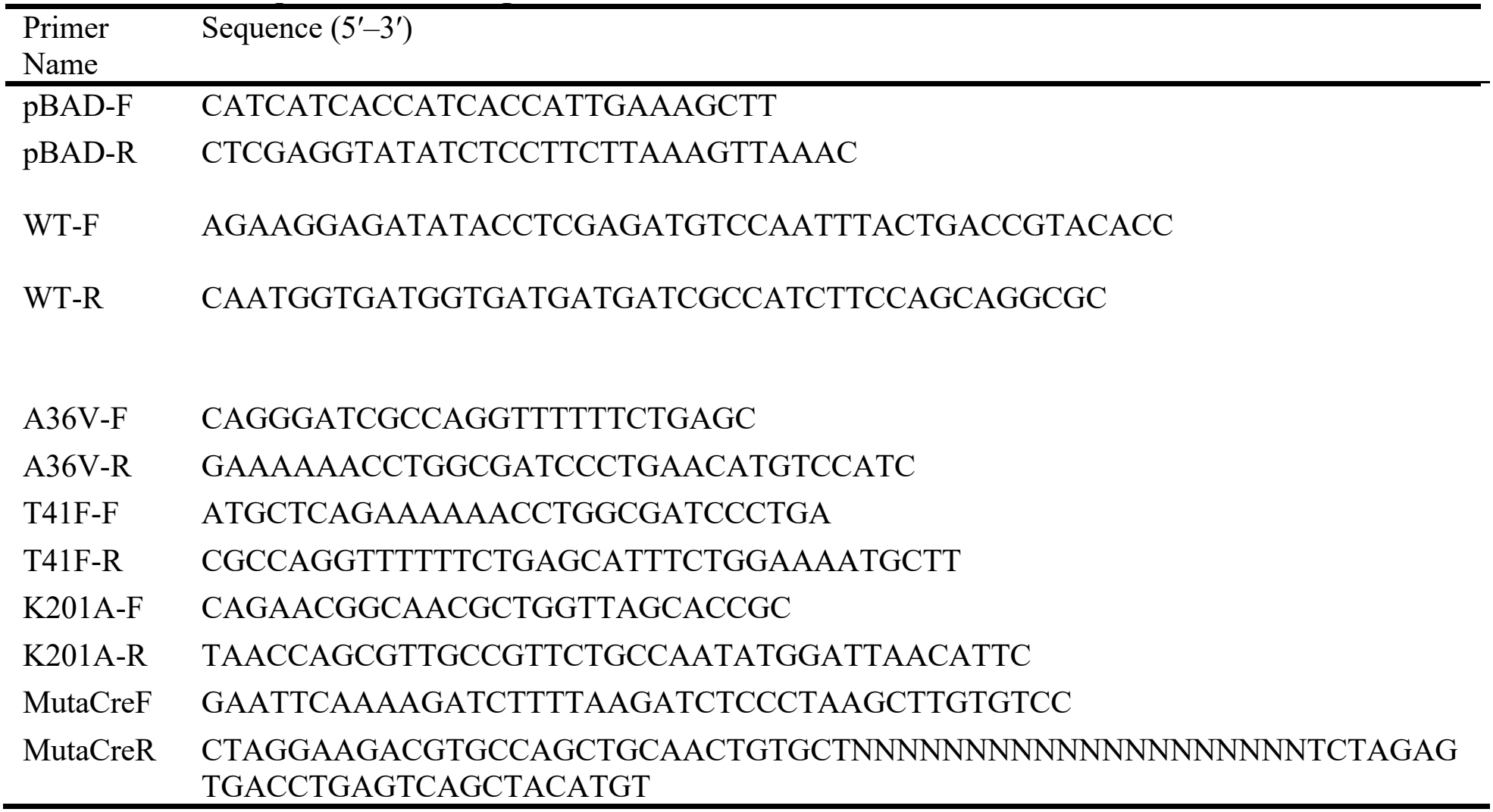
Primer sequences for mutagenesis.

**Table S3.**
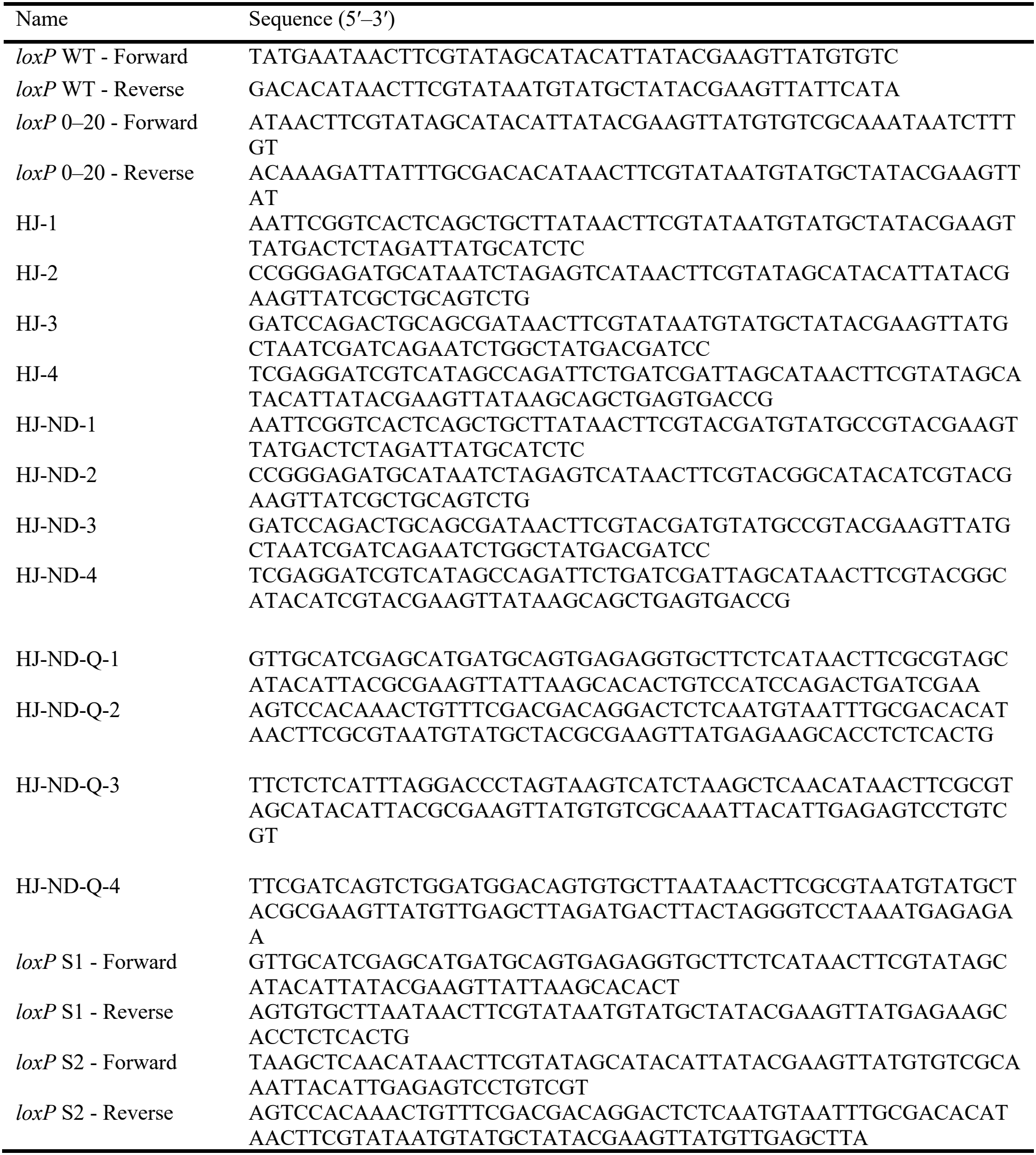
Oligonucleotides for preparing substrates.

**Table S4.**
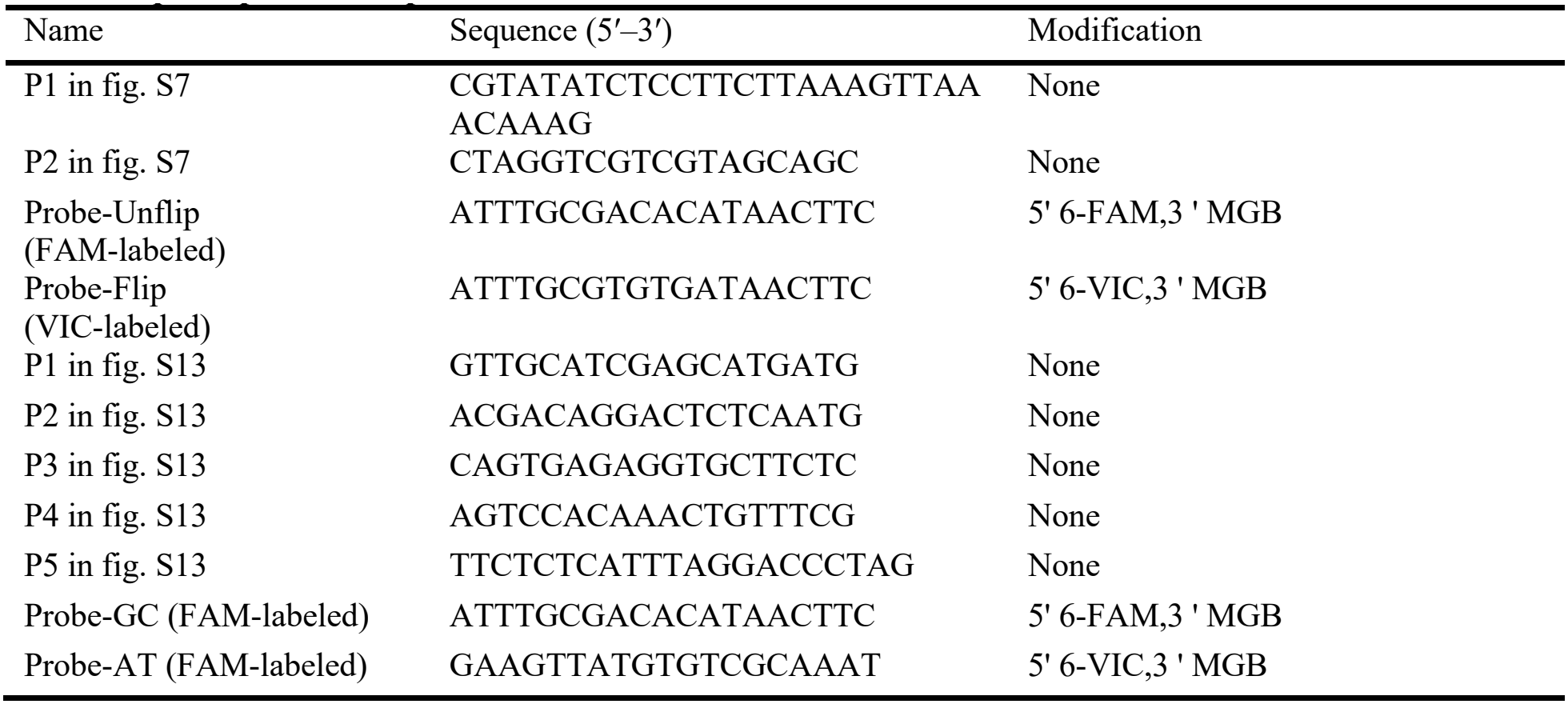
qPCR probes and primers.

**Table S5.**
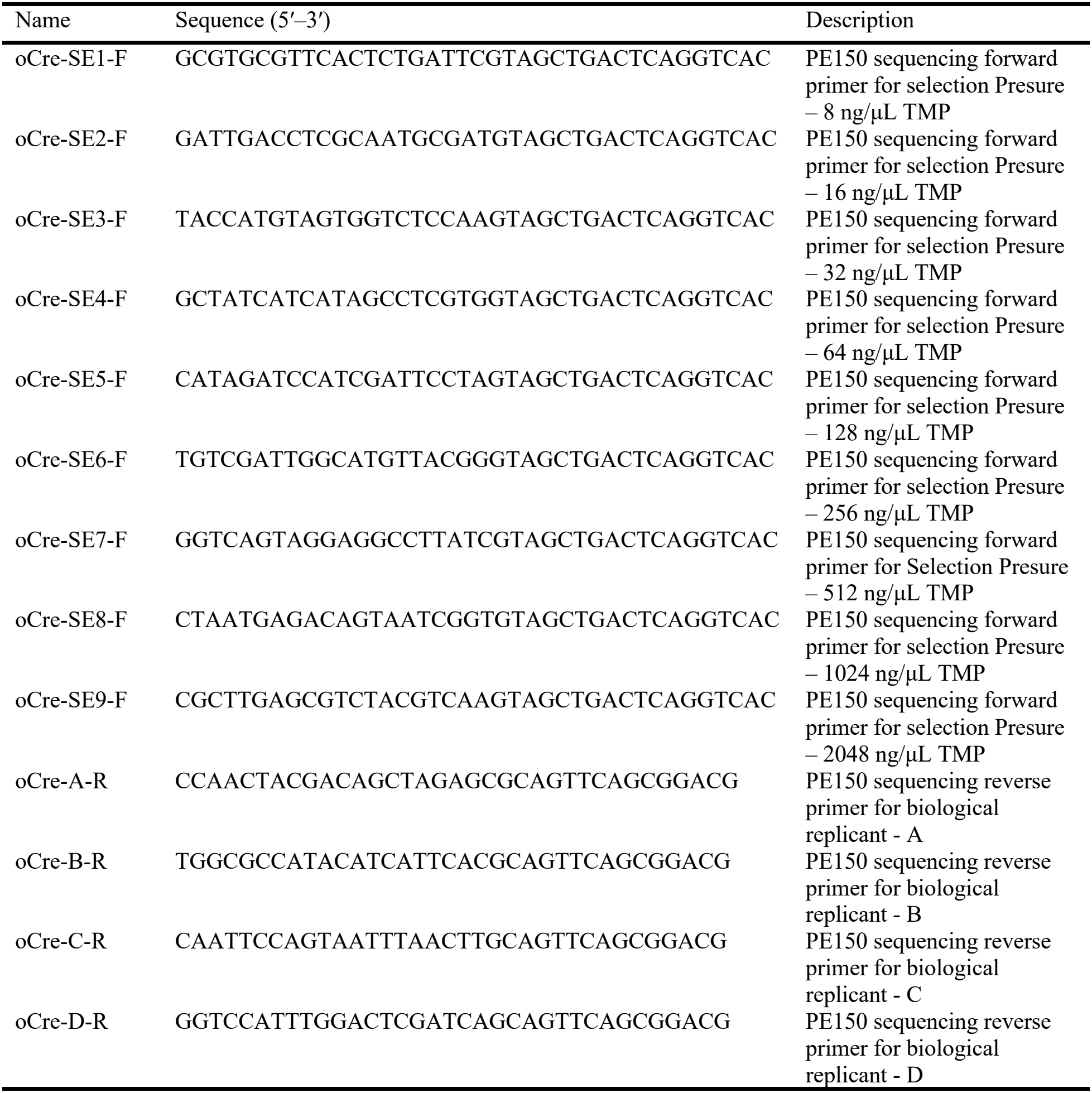
Primers for HTS.

